# IsoFuse: order-preserving isotonic recalibration of cell–cell communication scores in spatial transcriptomics

**DOI:** 10.64898/2026.12.13.773661

**Authors:** Hongjin Li, Zhenghang Chen

## Abstract

**Background:** Spatial transcriptomics supports the analysis of candidate cell–cell communication in pancreatic ductal adenocarcinoma, but accurate cell-type proportions do not necessarily yield better interaction rankings. Score adjustments can also reverse sender–receiver priorities within a ligand–receptor pair. We developed IsoFuse to integrate composition estimation and communication scoring with a recalibration step that preserves a specified within-pair ranking.

**Results:** IsoFuse comprises a cell-type-specific deconvolution ensemble (IsoFuse-Comp), multi-tool communication scoring (IsoFuse-Comm), and tie-aware isotonic recalibration (IsoFuse-Cal). In an in-protocol evaluation of 30 simulated parent samples at two sequencing depths, IsoFuse-Comp reduced root-mean-square error from 0.0635 for stability-weighted non-negative least squares to 0.0596. Across the downstream workflow, mean overall average precision increased from 0.5054 for the uncalibrated fusion branch to 0.5933, and within-pair average precision increased from 0.6942 to 0.7432. The latter improvement was attained before final recalibration. IsoFuse-Cal then combined complementary scoring evidence without changing any within-pair order or exact tie. In semi-synthetic simulations derived from three external donors, it retained mean within-pair average precision at 0.0714 while recovering 15 of 108 positives in the top 5%, compared with 13 for the starting scores; mean overall average precision increased from 0.003298 to 0.003405. The unconstrained SpaCCI-Gated comparator recovered 23 positives, illustrating the distinction between unrestricted retrieval and order-preserving updates.

**Conclusions:** IsoFuse unifies composition estimation, multi-tool communication scoring and order-preserving recalibration. It improves composition accuracy and communication ranking in the in-protocol benchmark and enables retrieval updates without changing the existing within-LR order in external semi-synthetic evaluation. The framework provides an explicit algorithmic constraint for integrating composition and communication evidence while retaining specified sender–receiver priorities.

## 1 Introduction

Pancreatic ductal adenocarcinoma (PDAC) has a heterogeneous microenvironment in which malignant, stromal and immune populations vary in abundance and spatial distribution [1, 2]. Identifying potential communication between these populations can help characterize how different cell types are organized within the tissue.

Spatial transcriptomics measures gene expression while retaining tissue location, providing evidence for prioritizing candidate communication relationships [3, 4]. In spot-based data, each measurement may combine signals from several cell types; deconvolution estimates their proportions to help relate the mixed expression profiles to the underlying populations. Communication scoring can then combine these estimates with ligand–receptor gene expression and spatial proximity to rank directed sender–receiver candidates [5]. These expression and spatial measurements provide indirect evidence of communication rather than direct measurements of functional signaling [6].

A candidate specifies one ligand–receptor pair (LR) and a directed sender–receiver cell-type pair. For example, an analyst might ask which sender and receiver cell types rank highest for CXCL12–CXCR4 (within-LR ranking), or which LRs rank highest for a fixed sender–receiver pair (cross-LR ranking). The overall ranking pools all candidates into a unified priority list for downstream investigation. If independent evidence or an analysis protocol fixes the order within an LR, the analyst may still want to adjust where those candidates appear on the overall list. A score update with an order constraint permits that adjustment while retaining the chosen within-LR priorities.

Composition accuracy and communication ranking answer different questions. An estimator can lower the overall error in cell proportions while increasing the errors for the particular cell types or neighborhoods that matter for an interaction. Deconvolution benchmarks assess accuracy and robustness across data characteristics, motivating evaluation beyond a single dataset or metric [7]. Score adjustments can also change the ranking directly. For example, an abundance term can favor candidates involving abundant cell types. We used benchmarks and diagnostic ablations to examine these effects across data sources and simulation protocols.

Existing approaches address different parts of this inference chain. Giotto and Squidpy provide spatial-neighborhood analyses and spatial statistics within broader spatial-omics workflows [8, 9]. RCTD and cell2location estimate spatial cell-type mixtures, while Tangram aligns reference transcriptomes with spatial measurements [10–12]. CellPhoneDB and CellChat prioritize candidate interactions using ligand–receptor knowledge and expression-derived scores [13, 14]. NicheNet links candidate ligands to downstream target-gene responses, providing a complementary view of intercellular communication [15]. Comparisons of communication methods show that both the scoring method and the interaction resource influence the resulting priorities, and LIANA+ integrates heterogeneous communication evidence within a common framework [16, 17]. These developments motivate evaluating composition estimation and communication ranking together. Our specific focus is score integration subject to an explicit within-LR order and tie constraint, rather than treating every improvement in overall retrieval as an acceptable change to that order.

The study uses three evaluation tiers to examine how composition estimates and scoring choices affect communication rankings. Methods describes the cohorts and evaluation criteria, followed by the composition ensemble, multi-tool scoring and order-preserving calibration. Results presents the in-protocol benchmark, the diagnostic ablations and the external semi-synthetic evaluation.

## 2 Methods

### 2.1 Framework overview

We use ‘IsoFuse’ for the complete workflow (IsoFuse-Comp, IsoFuse-Comm and IsoFuse-Cal) and ‘IsoFuse-Cal’ for the recalibration step alone. The workflow separates cell composition estimation, communication scoring and score calibration (Fig. 1A). IsoFuse-Comp uses spot-level expression and single-cell reference profiles. It combines three deconvolution estimates into one vector of cell-type proportions per spot. IsoFuse-Comm uses those proportions, spatial expression, coordinates and scores from SpaCCI, stLearn and COMMOT [18–20]. It scores every combination of an LR with a directed sender–receiver cell-type pair. IsoFuse-Cal takes a starting ranking from this scoring workflow and uses SpaCCI-Gated and Equal-Gated as auxiliary evidence. The update returns scores that preserve the starting order and exact ties within each LR. Relative ranks across distinct LRs and membership in the globally top-ranked candidates can change. We fixed the reference profiles, feature list, fitted scoring parameters and calibration settings before applying the workflow to the external donor simulations. Additional file 1 describes the settings and the prediction records used for the archived-run checks.

**Figure 1:**
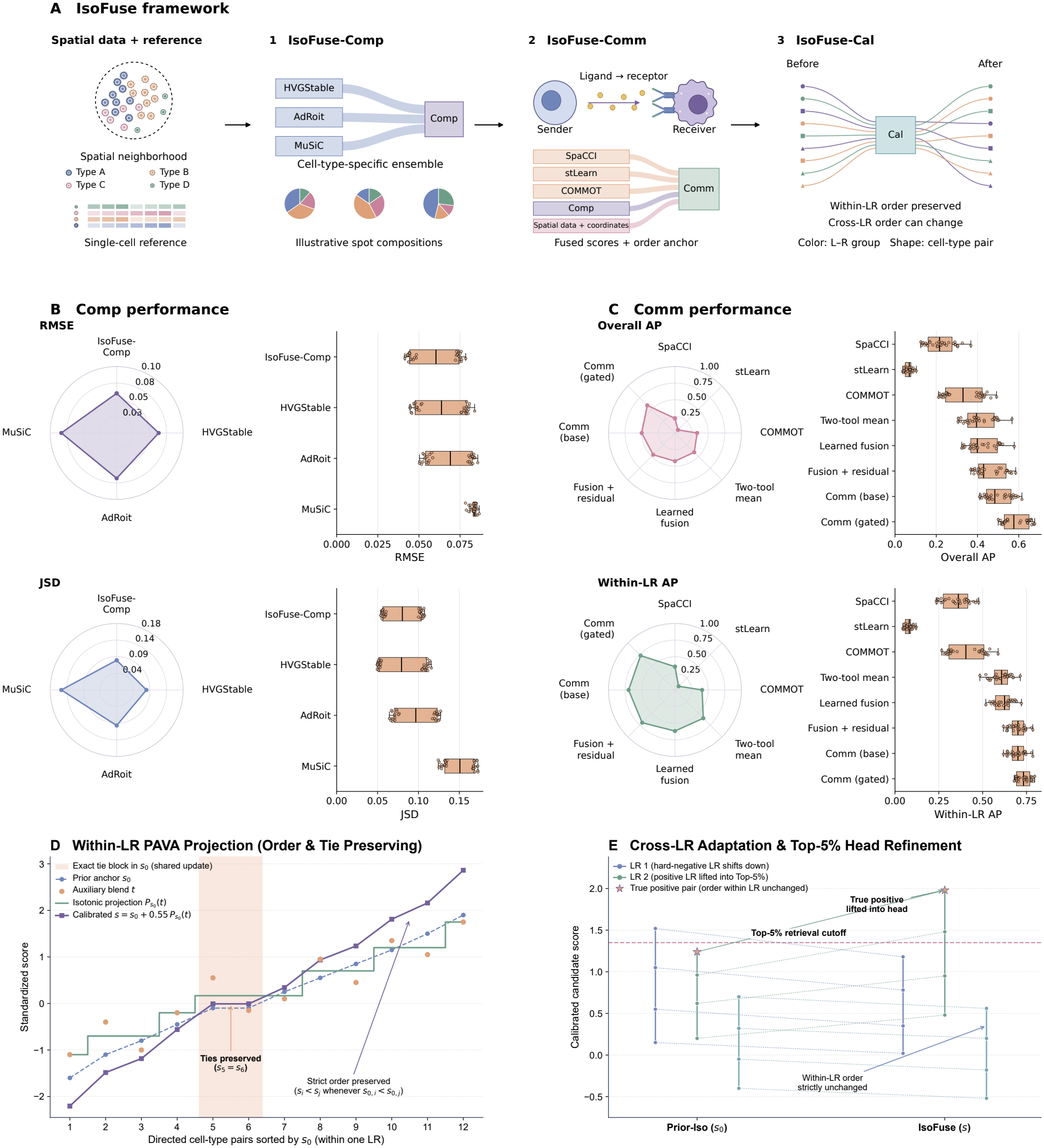
IsoFuse framework, representative performance, and order-preserving calibration. A Composition estimation, multi-tool communication scoring, and calibration. Cell drawings, ribbon widths, pie charts and example candidate links are schematic and do not represent measured tissue or fitted parameter magnitudes. B Original-depth in-protocol composition RMSE and base-2 JSD for 30 parent samples. Radar plots show means; boxplots show parent-level distributions. Lower values indicate smaller errors. C Overall AP and Within-LR AP under fixed IsoFuse-Comp inputs, using the same original-depth parent samples; higher values indicate better ranking. D Illustrative within-LR weighted PAVA projection with exact tie pooling. E Illustrative cross-LR reprioritization while preserving within-LR order. Panels B–C use original depth, whereas Fig. 2 also summarizes both depths.

**Figure 2:**
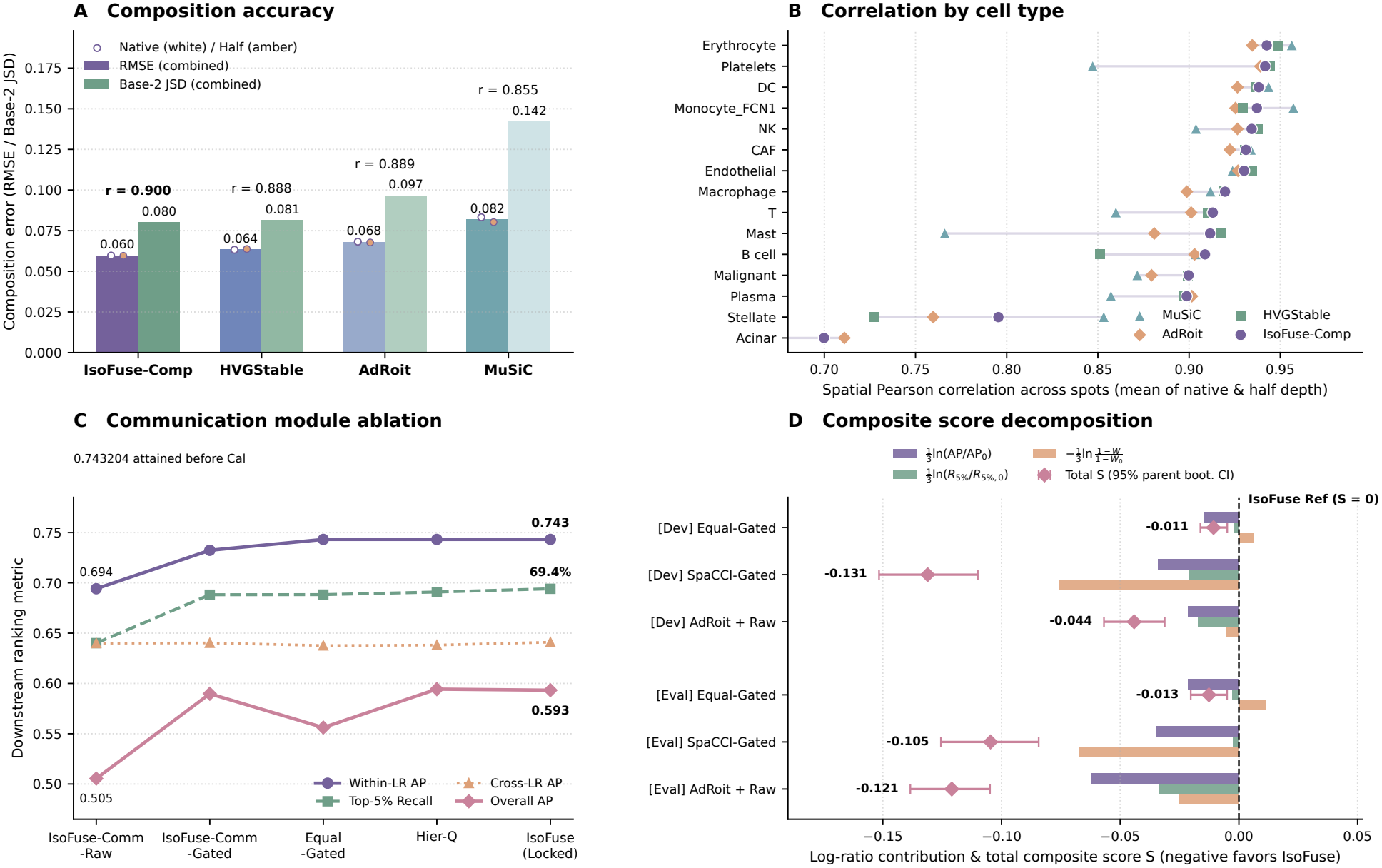
Benchmark performance on the Development and In-Protocol Evaluation cohorts. A Global upstream deconvolution accuracy (RMSE, base-2 JSD, and spatial Pearson r, with native- and half-depth markers) across four estimators on GSE242230-Eval (60 views). B Per-cell-type spatial Pearson correlation across all 15 PDAC cell types comparing IsoFuse-Comp against base estimators. C Progressive multi-scale downstream module ablation under fixed IsoFuse-Comp inputs across Overall AP, within-LR AP, cross-LR AP, and top-5% recall. Within-LR AP of 0.743204 is attained before final Cal. D Unified log-ratio composite score S relative to IsoFuse (0) with 95% paired-parent bootstrap intervals (2,000 resamples; seed 42) and three-component decomposition across Development and GSE242230-Eval.

### 2.2 Study design, cohorts, and simulation protocols

We used the Development Cohort for fitting and calibration selection, the In-Protocol Evaluation Cohort for comparison under the same simulator, and separate diagnostic and external semi-synthetic data for the other two tiers (Table 1).

**Table 1.** Three-tier overview of study cohorts, simulation protocols, and feature coverages. Semi-synthetic positive counts are per simulated slice, not totals for a cohort. Their prevalence is 36/(225*M* ), where *M* is the number of candidate LRs in that slice; the table reports the observed range.

| Tier | Cohort | Source & Units | Spatial & Positive Protocol (per slice) | Role & HVG Coverage |
|---|---|---|---|---|
| **I. In-Protocol** | Development Cohort | GSE242230-Dev + Visium (30 × 2 views) | Visium + NB natural co-expr. (∼5%) | Training & CV selection (100%) |
| **I. In-Protocol** | In-Protocol Evaluation | GSE242230-Eval + Visium (30 × 2 views) | Visium + NB natural co-expr. (∼5%) | Multi-scale ablation (100%) |
| **II. Diagnostic** | Held-out Donor WU7 | GSE242230 adenosquamous (1 donor, 3 simulated slices) | 16 × 16 grid + 36 positives per slice (0.087–0.098%) | Abundance-gate diagnostic (100%) |
| **II. Diagnostic** | Cross-Platform Cohort | GSE111672 inDrop (PDAC-A/B, 2 donors; 1 slice each) | 16 × 16 grid + 36 positives per slice (0.090–0.096%) | Platform stress test (86.25%) |
| **II. Diagnostic** | GSE202051-Diag | GSE202051 snRNA-seq (U5/U7/U8, 3 donors; 1 slice each) | 16 × 16 grid + 36 positives per slice (0.119–0.127%) | LR-offset diagnostic (95.35%) |
| **III. External Test** | GSE202051-Test | GSE202051 snRNA-seq (U10/U12/U18, 3 donors; 1 slice each) | 16 × 16 grid + 36 positives per slice (0.113–0.134%) | External semi-synthetic evaluation (95.35%) |

The two in-protocol cohorts used disjoint GSE242230 donor sets and shared three GSE233293 Visium layouts (GSM7421790–GSM7421792, under GSE233254) [21, 22]. Each cohort contained 30 simulated parent samples evaluated at native and half depth (60 views). The simulator used 15 cell types, 65 LRs and 12 cells per spot. Two composition regimes were simulated: a High regime, in which the dominant cell type occupies 10–12 of the 12 cells per spot, and a Mixed regime, in which it occupies 4–9. Expression and spatial patterns were generated by negative-binomial fitting (MASS::fitdistr) combined with allocation to spatially clustered (hotspot) and peripheral regions. Labels used median local normalized expression (counts per 10,000; CP10000) and co-occurrence in six-neighbor neighborhoods.

The diagnostic tier comprised WU7, PDAC-A/PDAC-B and U5/U7/U8 [23, 24]. The external tier used three other untreated GSE202051 donors, U10, U12 and U18, and covered 1,907 of the 2,000 frozen features. The donor inclusion criteria and per-seed comparisons are in Additional file 1. We simulated 16 × 16 grids with 12 cells per spot. There were 142, 132 and 119 candidate LRs for U10, U12 and U18, respectively. Each slice contained 36 semi-synthetic positives, introduced by in silico perturbation of local ligand and receptor expression. Each positive was matched to the three nearest unperturbed LRs by pre-perturbation expression within the same directed cell-type pair, yielding 108 comparison records per simulated slice (36 positives, each matched to three negatives). These 108 records per slice are distinct from the 108 positive candidates pooled across the three external donors. WU7 contributed three simulated slices, each with 36 positives (108 positive instances across the three slices); PDAC-A/PDAC-B, U5/U7/U8 and U10/U12/U18 each contributed one simulated slice per donor.

### 2.3 Evaluation metrics and statistical units

Composition accuracy was measured by spot-by-type root-mean-square error (RMSE), mean spot base-2 Jensen–Shannon divergence (JSD) and macro type-wise spatial Pearson correlation across non-constant types. For communication ranking, average precision (AP) was computed over all candidates (overall AP), averaged over LRs with positives (within-LR AP), or averaged over directed cell-type pairs with positives (cross-LR AP). The use of precision–recall summaries reflects the marked class imbalance in the semi-synthetic task [25]. AP follows the definition in Additional file 1 and is not replaced by trapezoidal PR-AUC.

Top-5% precision and recall were evaluated at *K* = ⌈0.05*N* ⌉ for *N* candidates, counting expected hits under a uniform draw from the boundary tie group. For each matched positive–negative pair, the win rate assigns 1, 0.5 or 0 as the positive ranks above, equal to, or below the negative. Matching was within the same directed cell-type pair, using Euclidean distances between mean log(1 + CP10000) ligand/receptor profiles for the in-protocol cohorts and pre-perturbation profiles for the external simulations. The composite score combines overall AP, top-5% recall and matched hard-negative win rate (Eq. 3).

For the two in-protocol cohorts, we averaged over seeds and depths within each of the 30 parents, then weighted parents equally. For external evaluation, we averaged across seeds within each donor and weighted the three donors equally. Parent samples and donors were the respective statistical units. The in-protocol evaluation and an earlier holdout were inspected during development, so the in-protocol comparisons are exploratory (Additional file 1).

### 2.4 Upstream cell-type deconvolution (IsoFuse-Comp)

For each spot *i*, proportions across *C* = 15 unified cell types were estimated by HVGStable (stability-weighted non-negative least squares on 2,000 frozen highly variable genes), AdRoit [26], and MuSiC [27]. Denoting the prediction of estimator *e* ∈ {1, 2, 3} at spot *i* for cell type *c* as *p*(*e, i, c*), IsoFuse-Comp learns a global logit weight *α*_*e*_ and a regularized cell-type-specific offset *δ*_*e,c*_ on the Development Cohort:

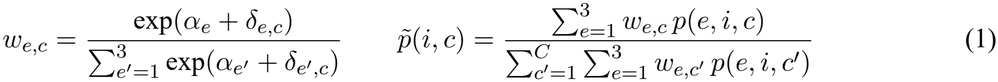

All reference profiles, gene lists, and ensemble weights were frozen prior to external validation.

### 2.5 Downstream multi-tool scoring and abundance gating (IsoFuse-Comm)

For each LR, all 15 × 15 = 225 directed sender–receiver cell-type pairs (including autocrine pairs) were enumerated. IsoFuse-Comm-Raw takes rank-standardized significance evidence from SpaCCI [18], stLearn [19], and COMMOT [20], combines them via learned non-negative weights (frozen weights: 0.3317, 0.0237, and 0.6446), adds a bounded residual derived from native interaction strength ranks, and adds an LR-level offset estimated from local expression and composition. The fitted stLearn weight was near zero (0.0237), so the fused score is dominated by SpaCCI and COMMOT; all three tools were retained in the frozen configuration to reproduce the archived pipeline.

Abundance gating adds two terms to a standardized score *z*:

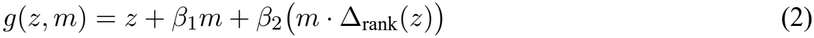

Here m transforms the sum of the sender and receiver abundances and Δ_rank_(*z*) gives more weight to candidates near the middle of the same LR’s ranking. The first term can shift all LR scores for a given sender–receiver pair. The second depends on each score’s rank. SpaCCI-Gated and Equal-Gated apply the same gate to SpaCCI scores and to the equally weighted SpaCCI and COMMOT ranks, respectively. The transformations and gate fitting are specified in Additional file 1.

### 2.6 Order-preserving communication score calibration (IsoFuse-Cal)

Prior-Iso supplies the starting scores *s*_0_. Its within-LR order is inherited from Equal-Gated through hierarchical quantile transport and subsequent isotonic adjustments (Additional file 1). Algorithm 1 uses the pool-adjacent-violators algorithm (PAVA) [28, 29] to fit an order-preserving update, then adds a scaled copy of that update to *s*_0_. Development-cohort selection fixed the SpaCCI-Gated weight at 0.75 and the update size at 0.55 (Additional file 1).

#### Algorithm 1. IsoFuse-Cal: order-preserving score update

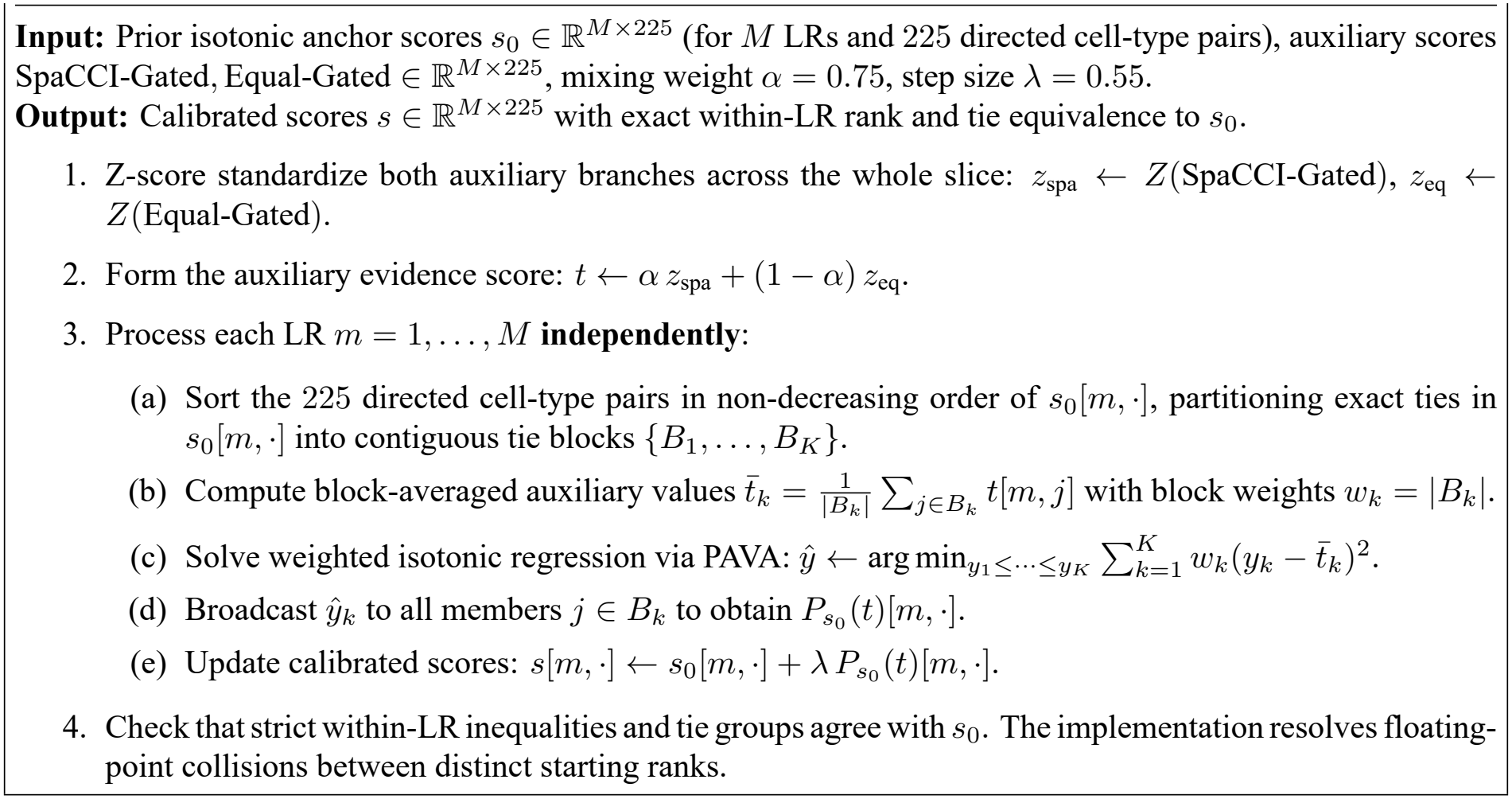

**Order-preservation proof**. For any two pairs *u, v* within the same LR, if *s*_0_(*u*) < *s*_0_(*v*), monotonicity of 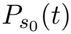 guarantees 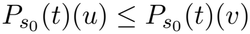; therefore *s*(*u*) < *s*(*v*). If *s*_0_(*u*) = *s*_0_(*v*), both belong to the same tie block *B*_*k*_ and receive identical updates, so *s*(*u*) = *s*(*v*). Thus, within-LR rankings and ties are preserved, while cross-LR rankings and global top-5% membership can change (Fig. 1D–E; conceptual illustration).

### 2.7 Composite score and uncertainty

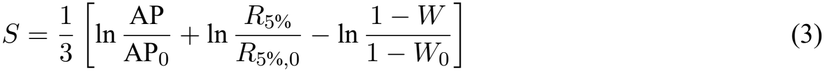

where the subscript 0 denotes IsoFuse, *R*_5%_ is top-5% recall and W is the matched hard-negative win rate. We report S alongside its component metrics. We computed its 95% intervals by paired parent bootstrap (2,000 resamples, seed 42; Additional file 1) [30].

## 3 Results

### 3.1 Benchmark performance on the Development and In-Protocol Evaluation cohorts

At original depth in the In-Protocol Evaluation Cohort, IsoFuse-Comp achieved RMSE 0.059674 and JSD 0.080372 (Fig. 1B). Combining original and half depths, IsoFuse-Comp achieved the best mean composition accuracy across the three metrics among the four evaluated estimators (Fig. 2A–B; Additional file 1: Table S1). Relative to HVGStable, IsoFuse-Comp reduced RMSE from 0.063501 to 0.059616 (−6.12%), lowered base-2 Jensen–Shannon divergence (JSD) from 0.081305 to 0.080014, and increased macro type-wise spatial Pearson correlation from 0.887695 to 0.900127, with consistent gains at both native and half sequencing depths.

With IsoFuse-Comp inputs fixed at original depth, the learned fusion and correction branches had higher mean Overall AP than the listed single-tool branches (Fig. 1C). Using IsoFuse-Comp estimates in all downstream configurations, abundance gating increased overall AP from 0.505401 to 0.589735 and within-LR AP from 0.694157 to 0.732384 (Fig. 2C and Additional file 1: Table S2). Equal-Gated achieved higher within-LR AP (0.743204), with overall AP of 0.556188. Hierarchical quantile transport (Hier-Q) achieved the same within-LR AP and an overall AP of 0.594353. Its cross-LR AP was 0.638123, compared with 0.640276 for IsoFuse-Comm-Gated.

An earlier projection with an update size of 0.12 achieved an overall AP of 0.594848 and top-5% recall of 69.10%. The final configuration selected on the development cohort recovered 69.41% of positives in the top 5%, with an overall AP of 0.593294. When both composition estimators were paired with IsoFuse-Comm-Gated, IsoFuse-Comp increased mean overall AP by 0.004479 and within-LR AP by 0.001789 relative to HVGStable. The corresponding parent-paired, Holm-adjusted test gave *P* = 0.879 and *P* = 1.000.

Among the four configurations compared in Table 2, IsoFuse had the highest overall AP and top-5% recall in both cohorts. Two earlier hierarchical variants achieved marginally higher overall AP in the in-protocol cohort (0.594848 and 0.594353 vs. 0.593294; Additional file 1: Table S2). The final configuration was selected using development-cohort criteria that prioritized top-5% retrieval and matched-negative discrimination rather than maximum overall AP in the in-protocol evaluation. Overall AP was 0.597271 in development and 0.593294 in the in-protocol evaluation, with top-5% recall of 64.80% and 69.41%, respectively. Equal-Gated had a higher matched hard-negative win rate in both comparisons. The composite score in Fig. 2D summarizes these three metrics relative to IsoFuse.

**Table 2.** Auxiliary composite-score comparison on the Development and In-Protocol Evaluation cohorts (30 parents per cohort; hard negatives matched by observed baseline expression within each view and directed cell-type pair).

| Cohort | Method | Overall AP | Top-5% Recall | Hard-Neg Win Rate | Composite Score *S* |
|---|---|---|---|---|---|
| Development | **IsoFuse (Comp + Comm + Cal)** | **0.597271** | **64.80%** | 93.69% | **0** |
| Development | Equal-Gated | 0.571244 | 64.41% | **93.81%** | −0.01069 |
| Development | AdRoit + IsoFuse-Comm-Raw | 0.559849 | 61.51% | 93.59% | −0.04414 |
| Development | SpaCCI-Gated | 0.538976 | 60.84% | 92.08% | −0.13110 |
| In-Protocol Evaluation | **IsoFuse (Comp + Comm + Cal)** | **0.593294** | **69.41%** | 92.48% | **0** |
| In-Protocol Evaluation | Equal-Gated | 0.556188 | 68.83% | **92.74%** | −0.01264 |
| In-Protocol Evaluation | SpaCCI-Gated | 0.534746 | 68.88% | 90.80% | −0.10463 |
| In-Protocol Evaluation | AdRoit + IsoFuse-Comm-Raw | 0.492280 | 62.76% | 91.89% | −0.12096 |

Within-LR AP of 0.743204 was already attained by Equal-Gated/Hier-Q, before the final calibration. The final frozen configuration had Cross-LR AP of 0.641017 and top-5% precision of 43.57% (Additional file 1: Table S2). These explored design decisions are not described retrospectively as preregistration.

### 3.2 Diagnostic ablations of abundance gating and LR-level offsets

We used the diagnostic cohorts in Table 1 to check whether an adjustment that helped in one setting also helped under a different donor or simulation protocol. Two ablations isolated settings where the adjustments reduced performance (Fig. 3).

**Figure 3:**
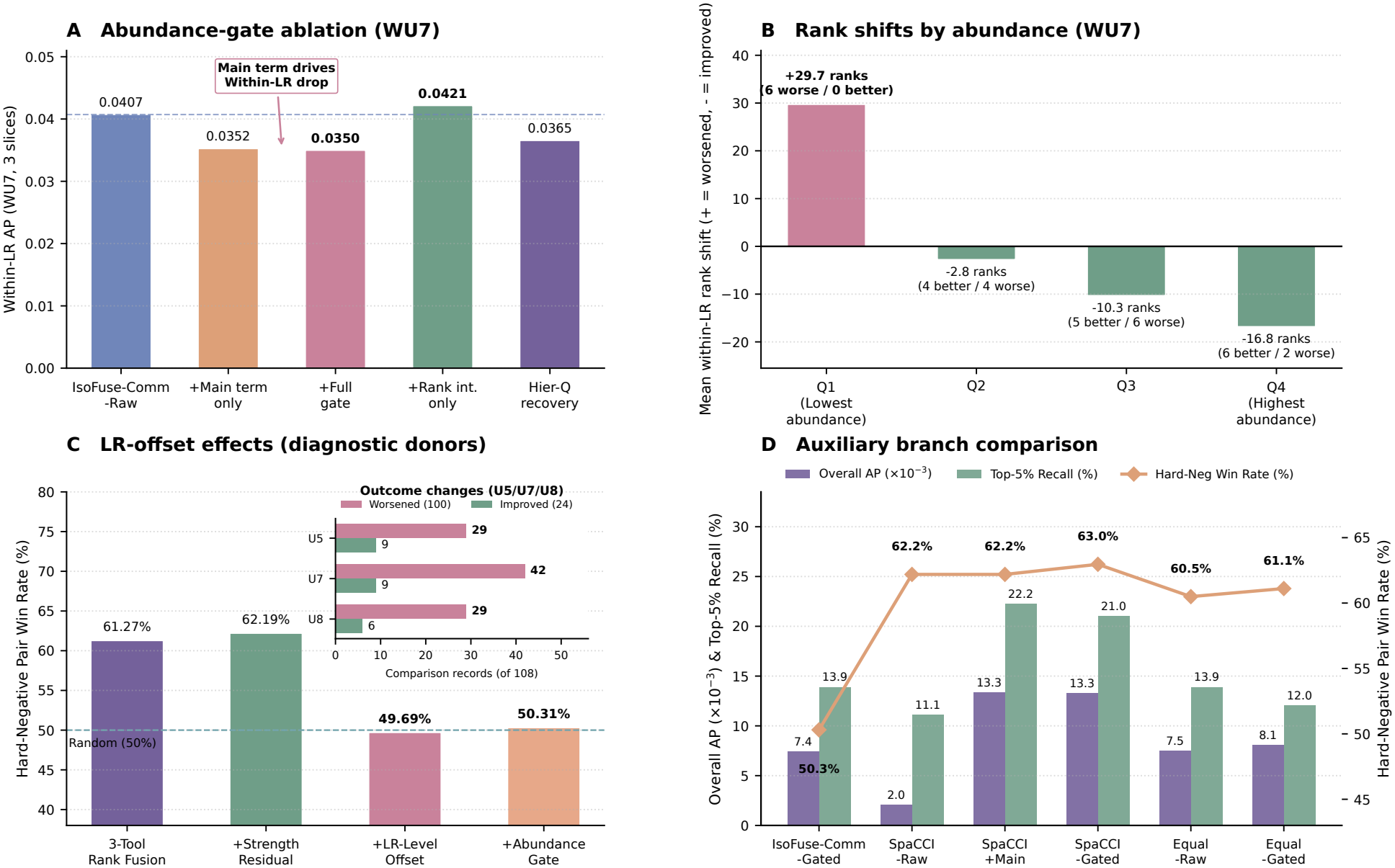
Diagnostic ablations isolating abundance-gate and LR-offset failure modes. A Component ablation of abundance gating on held-out donor WU7, showing that the additive abundance main term reduces within-LR AP whereas the rank-interaction term improves it. B Within-LR rank shift of positive interactions across sender–receiver abundance quartiles (Q1–Q4) on WU7, showing lowest-abundance Q1 positives drop by a mean of 29.7 ranks under full gating. C Multi-stage hard-negative pair win rate ablation on GSE202051-Diag (U5/U7/U8) showing global LR-level offsets drop win rate from 62.19% to 49.69%, with per-donor outcome-transition inset (5 win-to-loss and 95 tie-to-loss transitions versus 24 tie-to-win transitions across 324 comparison records). D Auxiliary branch evidence on GSE202051-Diag showing top-5% recall and hard-negative win rate gains for SpaCCI-Gated and Equal-Gated.

1. Effect of the abundance main term on low-abundance positives. On the held-out adenosquamous donor WU7 (GSE242230, 3 technical slices), IsoFuse-Comm-Raw achieved a within-LR AP of 0.04072, which dropped to 0.03496 under full abundance gating. Isolating the two gate terms revealed that adding only the abundance main effect reduced within-LR AP to 0.03523, whereas adding only the rank-interaction term improved it to 0.04215. Under full gating, positives in the lowest-abundance quartile fell by an average of 29.70 ranks within their respective LRs; Hier-Q partially recovered within-LR AP to 0.03654.
2. Effect of the LR-level offset on matched hard negatives. On the cross-platform inDrop cohort (GSE111672 [23], donors PDAC-A and PDAC-B; 86.25% frozen feature coverage), IsoFuse-Comm-Raw achieved a hard-negative win rate of 60.65%, whereas raw and gated SpaCCI+COMMOT equal-weight scoring reached 68.75% and 69.68%. Because matched pairs share identical sender and receiver cell types, the additive abundance main effect cancels out in score differences, indicating that the additive abundance main effect alone does not explain the discrimination gap. On the External Diagnostic snRNA-seq cohort (GSE202051-Diag, donors U5, U7, and U8 [24]; 95.35% coverage), IsoFuse-Comm with strength residuals achieved a 62.19% hard-negative win rate, but enabling the final LR-level offset dropped it to 49.69% (5 win-to-loss, 95 tie-to-loss, and 24 tie-to-win transitions; Additional file 1: Table S6), even though the same offset had increased Overall AP from 0.531963 to 0.560304 on the Development Cohort. Conversely, adding the abundance main term to standalone SpaCCI on GSE202051-Diag raised Overall AP from 0.002049 to 0.013334 and top-5% recall from 11.11% to 22.22%.

### 3.3 External donor-based semi-synthetic evaluation

We evaluated IsoFuse and its single-branch variants on semi-synthetic datasets built from single-nucleus RNA-sequencing profiles of three untreated PDAC donors (U10, U12 and U18) from GSE202051 [24]. Each donor’s dataset contained 36 semi-synthetic positives. Table 3A holds the IsoFuse-Comp inputs fixed and weights the donors equally. The full update used *α* = 0.75 and *λ* = 0.55. The single-branch variants used *α* = 1.0 (IsoFuse-Spa) or *α* = 0.0 (IsoFuse-Eq).

**Table 3.** External donor-based semi-synthetic evaluation on GSE202051-Test (U10, U12, and U18 equal-weighted donor mean). **A** Downstream calibration comparison under IsoFuse-Comp inputs. **B** Fixed-budget comparison across four upstream deconvolution estimators coupled with IsoFuse (mean external RMSE across U10/U12/U18 shown in parentheses).

| Method / Configuration | Overall AP | Within-LR AP | Cross-LR AP | Top-5% Prec. | Top-5% Rec. | Hard-Neg Win |
|---|---|---|---|---|---|---|
| **A. Downstream strategies under IsoFuse-Comp inputs** |  |  |  |  |  |  |
| IsoFuse-Comm-Raw | 0.002864 | 0.065479 | 0.077929 | 0.32% | 12.96% | 54.94% |
| Prior-Iso (*s*<sub>0</sub>) | 0.003298 | 0.071402 | 0.081057 | 0.30% | 12.04% | 58.02% |
| **IsoFuse (***α* = 0.75, *λ* = 0.55**)** | **0.003405** | **0.071402** | **0.082633** | **0.34%** | **13.89%** | **59.16%** |
| IsoFuse-Spa (*α* = 1.0) | 0.003425 | 0.071402 | 0.083391 | 0.34% | 13.89% | 58.85% |
| IsoFuse-Eq (*α* = 0.0) | 0.003318 | 0.071402 | 0.079516 | 0.30% | 12.04% | 58.74% |
| SpaCCI-Gated | **0.004495** | **0.089838** | **0.090046** | **0.51%** | **21.30%** | 62.35% |
| Equal-Gated | 0.003390 | 0.071402 | 0.079123 | 0.32% | 12.96% | **65.59%** |
| **B. Upstream deconvolution estimators coupled with IsoFuse (mean external snRNA RMSE)** |  |  |  |  |  |  |
| **IsoFuse-Comp** (RMSE 0.0842) | 0.003405 | **0.071402** | 0.082633 | 0.34% | 13.89% | 59.16% |
| HVGStable (RMSE 0.1010) | 0.003051 | 0.061185 | 0.089168 | 0.27% | 11.11% | 58.33% |
| **AdRoit** (RMSE **0.0696**) | **0.004119** | 0.068236 | **0.115528** | **0.47%** | **19.44%** | **65.33%** |
| MuSiC (RMSE 0.1695) | 0.001824 | 0.034430 | 0.042809 | 0.13% | 5.56% | 42.80% |

Under the strict order and tie constraint, mean within-LR AP remained 0.071402 by construction. IsoFuse recovered 5, 4 and 6 of the 36 semi-synthetic positives per donor in U10, U12 and U18, respectively (15 of 108 positives overall). Prior-Iso recovered 4, 4 and 5 (13 overall), so IsoFuse gained one hit each in U10 and U18 (Fig. 4B and Additional file 1: Table S3). This adjustment increased top-5% precision from 0.30% to 0.34%, mean overall AP from 0.003298 to 0.003405, and mean cross-LR AP from 0.081057 to 0.082633.

**Figure 4:**
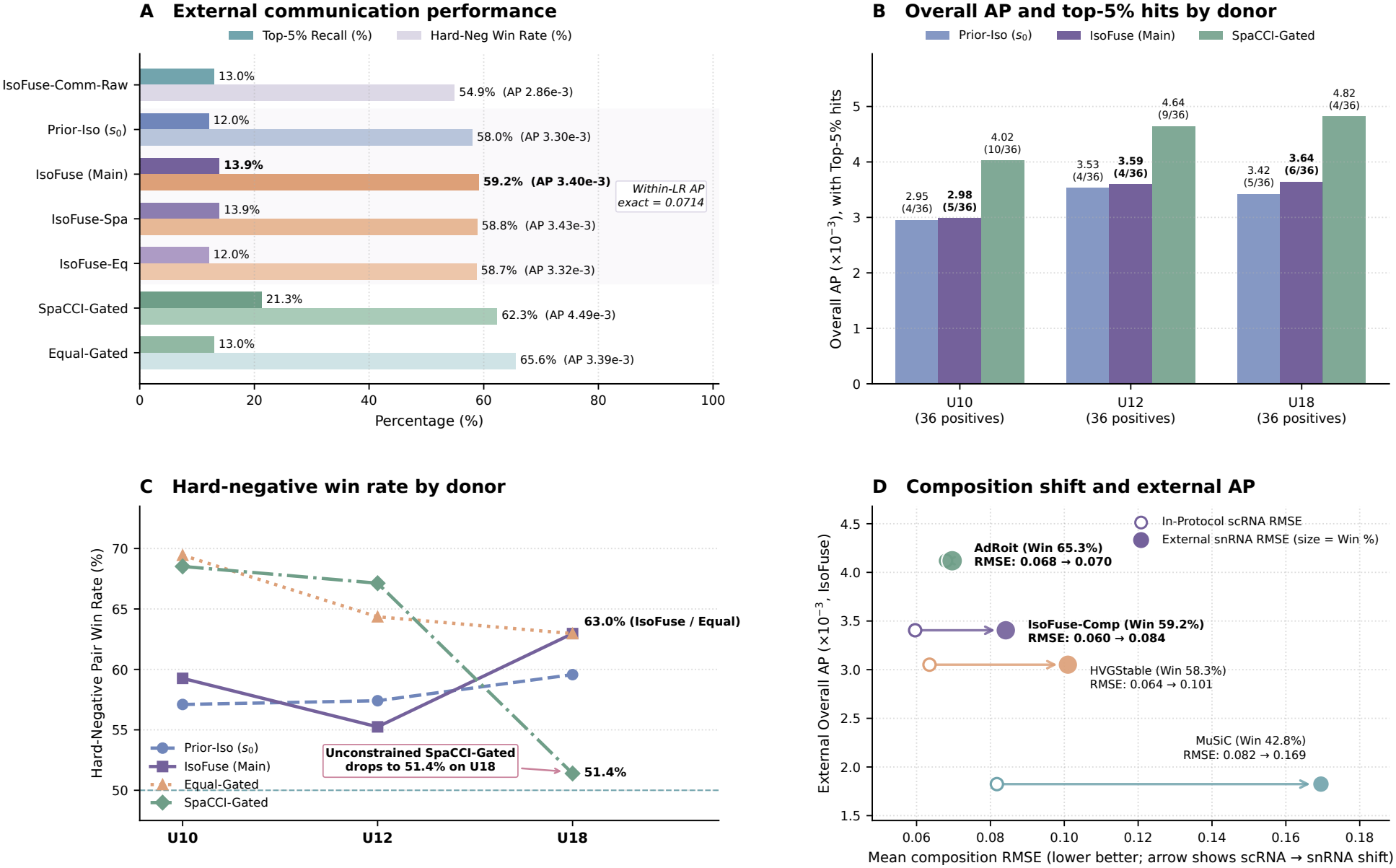
External semi-synthetic evaluation on GSE202051-Test. A Donor means for top-5% recall, matched hard-negative win rate and overall AP, with equal donor weights and fixed IsoFuse-Comp inputs. The isotonic family preserves within-LR AP (0.0714). B Overall AP and top-5% hits by donor for Prior-Iso, IsoFuse and SpaCCI-Gated (36 positives per donor). C Matched hard-negative win rates by donor. Each point averages three seeds for one donor. Lines identify the same method across independent donors and do not represent a time course. D Composition RMSE under the internal scRNA- and external snRNA-derived simulation protocols. Open and filled points distinguish the in-protocol and external composition errors; arrows associate the two measurements for the same estimator. The vertical coordinate is external overall AP, and filled-point area indicates external matched-negative win rate. The arrows do not isolate a causal effect of sequencing platform. The two protocols also differ in how spatial data and labels were generated.

IsoFuse-Spa recovered the same number of positives as IsoFuse and had a mean overall AP of 0.003425. SpaCCI-Gated, which allows changes to the within-LR order, recovered 23 positives and reached a mean overall AP of 0.004495. Its hit counts were 10 for U10, nine for U12 and four for U18, compared with five, four and six for IsoFuse. Equal-Gated had the highest mean matched hard-negative win rate (65.59%), compared with 59.16% for IsoFuse and 58.02% for Prior-Iso.

The donor-level results differed (Fig. 4C). For U12, IsoFuse reduced matched hard-negative win rate from 57.41% to 55.25%. SpaCCI-Gated had a win rate of 51.39% on U18, compared with 62.96% for IsoFuse and Equal-Gated. These are comparisons among three independent donors, not temporal trajectories or evidence of a general robustness advantage.

With the same IsoFuse scoring and calibration procedure, AdRoit had a lower mean composition RMSE than IsoFuse-Comp (0.0696 vs. 0.0842) on these donors. It also yielded higher overall AP (0.004119 vs. 0.003405), cross-LR AP (0.115528 vs. 0.082633) and top-5% recall (19.44% vs. 13.89%). IsoFuse-Comp gave the higher within-LR AP (0.071402 vs. 0.068236). AdRoit had lower RMSE and Jensen–Shannon divergence on each donor (Table 3B and Fig. 4D).

## 4 Discussion

### 4.1 What the final update preserves

IsoFuse-Cal preserves strict inequalities and exact ties in the Prior-Iso scores within each LR. With the same candidates and AP calculation, within-LR AP is therefore identical. The update can change score gaps and the positions of candidates across LRs and in the overall ranking. Any errors in the starting within-LR order carry through to the final scores. A potential application is a workflow in which orthogonal experimental evidence supports a sender–receiver ranking that researchers wish to preserve during further prioritization. IsoFuse-Cal can enforce that specified ranking while allowing cross-LR score adjustment. In this benchmark, however, the protected order was derived from model scores rather than independent experimental evidence.

### 4.2 Performance of constrained and unconstrained scoring

In three donor-derived simulations, IsoFuse recovered two additional semi-synthetic positives relative to Prior-Iso in the top 5%. SpaCCI-Gated recovered more positives overall, and Equal-Gated led on mean matched hard-negative win rate. The configurations differ in how they construct scores, not only in whether the order is constrained. Isolating the contribution of the order constraint would require a comparison with all other scoring steps held fixed. The donor-specific results are descriptive.

### 4.3 Composition estimates and scoring under different simulation protocols

The relative performance of the composition estimators changed across protocols. IsoFuse-Comp had lower error in the in-protocol benchmark, and AdRoit had lower error and yielded higher overall communication AP in the external simulations. This motivates evaluating the composition estimator alongside the downstream task when applying the workflow in a new setting. Cell profiling, spatial layout, candidate coverage, label construction and positive prevalence all differ between these benchmarks, limiting the attribution of the observed differences to sequencing platform.

The diagnostic ablations also show that the effect of a score adjustment depends on the setting and endpoint. In the WU7 simulation, adding the abundance main effect lowered within-LR AP. The LR-level offset increased overall AP in development, while lowering matched hard-negative win rate in the separate diagnostic cohort. In both benchmarks, prediction methods could benefit from expression and neighborhood cues used to construct the labels. Abundance matching addresses one source of dependence, and the remaining expression and spatial structure can still influence performance.

### 4.4 Limitations and future work

The external simulations used real donor expression to construct spatial layouts and introduce expression-based interaction labels. They test recovery of semi-synthetic positives. Candidate coverage, positive prevalence and label generation differ across protocols, and matched-negative discrimination and overall AP describe different aspects of performance. Independent spatial or functional measurements would be needed to assess biological communication and the starting rankings.

The in-protocol evaluation shared spatial templates with development and was inspected during method development. Geometry-group selection used incomplete nesting of base-model fitting. The external evaluation comprised three donors from one cohort. Protocol-matched simulations, a new donor cohort and independent spatial or functional evidence would help test the scope of these findings.

Weighted PAVA retains the auxiliary mean within each LR, so part of the observed gain may come from shifting all scores in an LR by the same amount. A matched comparison of mean-only shifts, centered projection updates and the full update would help separate these effects. A further extension could preserve high-confidence comparisons while allowing changes where the initial order is uncertain.

## 5 Conclusions

IsoFuse connects cell-type-specific composition estimation, multi-tool communication evidence fusion and order-preserving score recalibration in a single analysis framework. The in-protocol benchmark shows improved deconvolution accuracy and higher overall and within-LR AP for the complete workflow relative to the raw fusion branch. The final calibration separates the within-LR priorities to be protected from the auxiliary evidence used to update scores: it preserves strict comparisons and exact ties while permitting cross-LR priorities to change. In semi-synthetic simulations derived from three external donors, the update recovered two additional positives relative to the starting scores without changing within-LR AP. The contribution is a unified treatment of composition estimation, communication scoring and ranking constraints, with an explicit distinction between within-LR identification and cross-LR retrieval. This provides a reusable method for communication analyses that require an existing sender–receiver priority order to remain intact.

## List of abbreviations

AP: Average precision
CAF: Cancer-associated fibroblast
CP10000: Counts per 10,000
HVG: Highly variable gene
JSD: Jensen–Shannon divergence
LR: Ligand–receptor pair
NB: Negative binomial
PAVA: Pool-adjacent-violators algorithm
PDAC: Pancreatic ductal adenocarcinoma
RMSE: Root-mean-square error
scRNA-seq / snRNA-seq: Single-cell / single-nucleus RNA sequencing.

## Declarations

### Data sources and research context

This study reanalyzed previously published datasets available through NCBI GEO under GSE242230 [21], GSE233254 (spatial subseries GSE233293) [22], GSE111672 [23], and GSE202051 [24], together with computationally generated simulations. No new participants were recruited and no new animal experiments were conducted for this study.

Additional file 1 provides detailed methods, mathematical derivations, evaluation definitions and Supplementary Tables S1–S13. The reported settings distinguish the archived analyses from analytical examples; the latter are explanatory calculations rather than additional biological experiments.

