## Supplementary Methods and Tables for "IsoFuse: order-preserving isotonic recalibration of cell–cell communication scores in spatial transcriptomics"

### Additional file 1: Detailed methods and experimental documentation

#### Supplementary methods, derivations and experimental details

#### S1. Scope, notation and computational units

This supplement specifies the calculations behind the reported IsoFuse workflow. It distinguishes operations used in archived predictions, mathematical properties of those operations, and numerical examples used only to explain them. The examples below are analytical examples, not additional biological samples or new performance experiments. The six original result tables are retained as Tables S1–S6; Tables S7 onward document notation, inputs and experimental units.

A slice contains $N_s$ spatial spots, $G$ measured genes, $T = 15$ harmonized cell types and $M$ eligible ligand–receptor pairs (LRs). Expression is $X \in \mathbb{R}_{\geq 0}^{N_s \times G}$, coordinates are $U \in \mathbb{R}^{N_s \times 2}$, and composition estimates are $P \in \mathbb{R}_{\geq 0}^{N_s \times T}$. Each row of a valid composition sums to one. A communication candidate is $(m, a, b)$: LR index $m$, sender type $a$ and receiver type $b$. Sender and receiver are ordered and $a = b$ is included.

Scores and labels can be represented as $M \times T \times T$ arrays, or reshaped to $M \times 225$. The column map can be written $c = Ta + b$ for zero-based indices. A reshape is valid only when the same type order is used on both axes. Candidate identity is determined by LR, sender and receiver keys, rather than by an incidental row number. In particular, sorting candidates for projection must be followed by the inverse permutation before evaluation.

Three ranking questions are kept separate. Overall ranking pools all $225M$ candidates. Within-LR ranking compares the 225 type pairs in a row. Cross-LR ranking compares the $M$ LRs in a fixed type-pair column. A transformation can preserve the first row-wise task exactly while changing either of the other two rankings. This distinction is the reason that unchanged Within-LR AP and changed Overall AP can occur together without contradiction.

#### S2. Cohorts, depth views and reference information

The in-protocol Development and Evaluation cohorts each contain 30 simulated parent samples. Each parent contributes a native-depth and a half-depth view, producing 60 views per cohort. The two views share a parent identity and are not independent biological replicates. The cohorts use disjoint GSE242230 donor sets and three shared Visium geometries, denoted PDAC1, PDAC2 and PDAC3 in the archived selection scripts. Sharing geometry permits a controlled in-protocol comparison; it does not make the Evaluation Cohort an unseen-platform test.

The in-protocol simulator uses 15 cell types, 65 LRs and 12 constituent cells per spot. In the High regime, 10–12 cells belong to the dominant type; in the Mixed regime, 4–9 do. The documented construction combines negative-binomial expression modeling with allocation to hotspot and peripheral regions. Its labels depend on local CP10000 expression and six-neighbor co-occurrence. These are properties of the benchmark, not independent evidence that a functional interaction occurred.

The diagnostic and external semi-synthetic slices instead use $16 \times 16$ grids with 12 sampled cells per spot. Each simulated slice has 36 positive candidates introduced by local ligand/receptor expression perturbation and 108 matched positive–negative comparison records. WU7 contributes three simulated slices from one donor. PDAC-A/B, U5/U7/U8 and U10/U12/U18 each contribute one slice per donor. Table S8 lists all 11 slice identifiers, simulation seeds and LR counts, preventing confusion between donor, simulated slice, depth and model seed.

The frozen feature list contains 2,000 genes. External GSE202051 simulations cover 1,907 of them, or 95.35%. Feature coverage is a count of observed identifiers relative to that list; it is not a measure of reference suitability or deconvolution accuracy. Fixing a feature list does not remove differences in cell populations, measurement technology or the semi-synthetic label protocol.

#### S3. Composition ensemble: parameterization and simplex constraint

HVGStable, AdRoit and MuSiC provide three proportion vectors per spot. HVGStable is the stability-weighted nonnegative least-squares estimator using the frozen 2,000-HVG reference. It is not interchangeable with a full-gene or unweighted NNLS fit. IsoFuse-Comp combines the experts with type-specific weights rather than selecting a single estimator for every cell type. Its fitted parameters are global expert logits $\alpha_e$ and regularized expert-by-type offsets $\delta_{e,c}$.

$$w_{e,c} = \frac{\exp(\alpha_e + \delta_{e,c})}{\sum_{e'=1}^{3} \exp(\alpha_{e'} + \delta_{e',c})}, \quad q_{i,c} = \sum_{e=1}^{3} w_{e,c} p_e(i,c), \quad \widetilde{p}_{i,c} = \frac{q_{i,c}}{\sum_{c'=1}^{T} q_{i,c'}} \tag{S1}$$

For each type, $w_{e,c} > 0$ and $\sum_e w_{e,c} = 1$. Therefore $q_{i,c} \geq 0$. If the input experts are valid nonzero compositions, at least one $q_{i,c}$ is positive, giving a positive denominator and $\sum_c \widetilde{p}_{i,c} = 1$. The second normalization is necessary because the expert weights depend on $c$: in general $\sum_c \sum_e w_{e,c} p_e(i,c) \neq 1$.

This is an estimator of a composition vector, not a calibrated uncertainty distribution. The three input point estimates and their learned weights do not provide posterior intervals for cell abundance. A valid simplex output need not have lower error for each cell type or donor. The external comparison in Table 3B is therefore reported independently of the in-protocol composition result.

The softmax depends on $\alpha_e + \delta_{e,c}$ rather than the two terms separately. Adding a common constant to all expert logits for one type leaves its weights unchanged. Raw parameter magnitudes should thus not be interpreted as identifiable biological effects; the normalized weights and the final predicted proportions are the operational quantities. All reference matrices, feature ordering and fitted weights are fixed before external prediction.

#### S4. Communication evidence alignment and frozen score stages

The archived replay constructs the full candidate grid from `COMMON_LR.tsv` and the ordered columns of the composition file. The joint key is `interaction_name, sender, receiver`. SpaCCI, stLearn and COMMOT outputs are left-joined to this grid with one-to-one validation. Duplicate keys are rejected before merging. Thus candidate inclusion is defined by the common LR list and the 15-type product, rather than by restricting analysis to candidates returned as significant by an individual tool.

The replay reads SpaCCI support and native-formula intensity from `STRUCTURAL_SUPPORT_AUDIT.tsv`; structurally unsupported intensity is set to zero by that export. COMMOT supplies dominant-cluster score and permutation significance fields. stLearn supplies type-pair counts and significance; its ligand/receptor name is mapped back to the common interaction identifier. These fields are not interchangeable, and a nonreturned tool record is not automatically evidence that a biological interaction is absent. The alignment export retains missing fields for downstream handling by the frozen scorer.

The raw communication chain contains learned nonnegative rank fusion, a native-strength residual and an LR-shared offset. The reported frozen rank weights for SpaCCI, stLearn and COMMOT are 0.3317, 0.0237 and 0.6446. The small stLearn weight means that this fitted fusion is driven mainly by SpaCCI and COMMOT; retaining all three inputs reproduces the reported chain rather than establishing that each tool contributes equally.

The replay loads three separate checkpoints and their source-context scalers: global nonnegative rank weights, native-strength residual and observed-local LR correction. A source-context scaler belonging to a trained base model must not be replaced by a scaler refitted on an external donor. This differs from the label-free, within-slice Z-score operation used to blend auxiliary communication scores below. Table S11 describes the serialized prediction fields and Table S12 separates fitted parameters, fixed recipes and evaluation-only quantities.

#### S5. Abundance gating: transformations and pairwise fitting

For sender type $a$ and receiver type $b$, define the slice means $\bar{p}_a = N_s^{-1} \sum_i p_{i,a}$ and $\bar{p}_b = N_s^{-1} \sum_i p_{i,b}$. The abundance covariate and triangular rank feature are

$$m_{ab} = \tanh\{\log(\bar{p}_a + \bar{p}_b + \epsilon)\}, \qquad h(r) = 1 - \left| \frac{2(r - 0.5)}{225} - 1 \right| \tag{S2}$$

Here $\epsilon$ is a numerical floor, and $r$ is the within-LR rank, using the archived rank convention. For ranks 1 through 225, $h$ peaks at rank 113 and decreases symmetrically toward the extremes. It is a rank-location feature, not an estimate of uncertainty. The gated score is

$$g(z, m) = z + \beta_1 m + \beta_2 m h(r(z)) \tag{S3}$$

The two regressors are $m$ and $mh$. They are applied separately to the full raw chain, the SpaCCI+COMMOT equal-rank branch and SpaCCI, using each branch’s fitted coefficients. A zero coefficient vector reproduces the standardized branch. The gate does not update the composition predictions themselves.

For sampled positive–negative comparisons, write $o_j = z_j^+ - z_j^-$ and $x_j = f_j^+ - f_j^-$ for the fixed score and feature differences. The pairwise logistic objective has the form

$$L(\beta) = \sum_j \omega_j \log[1 + \exp\{-(o_j + x_j^\top \beta)\}] + \eta \|\beta\|_2^2 \tag{S4}$$

The reported gate fitting uses L-BFGS-B, $\eta = 0.02$ and a maximum of 200 iterations. The SpaCCI geometry-fold fitter visible in the archived `order_fusion.py` constrains each of its two coefficients to $[-2, 2]$. Pair generation is delegated to the archived pair-construction routine; the number of training comparisons must not be inferred from the number of biological samples. In that fold fitter, concatenated per-view weights are divided by the number of contributing views. No gate is refit using an external donor’s labels.

#### S6. Gate derivatives and diagnostic cancellation

Let $v_j = o_j + x_j^\top \beta$ and $\sigma(v) = (1 + e^{-v})^{-1}$. Differentiating the objective in Section S5 gives

$$\nabla L = -\sum_j \omega_j x_j \sigma(-v_j) + 2\eta\beta \tag{S5}$$

$$\nabla^2 L = \sum_j \omega_j x_j x_j^\top \sigma(v_j) \sigma(-v_j) + 2\eta I \tag{S6}$$

For nonnegative comparison weights and $\eta > 0$, the Hessian is positive definite. Thus this fixed-feature gate objective is strictly convex; this statement does not apply to the entire composition and communication pipeline. Stable evaluation of the loss uses a softplus/log-add-exp form instead of directly exponentiating a large negative margin.

Holding rank features fixed, increasing total sender/receiver abundance increases $m$, since

$$\frac{\partial m}{\partial u} = \frac{1 - \tanh^2\{\log(u + \epsilon)\}}{u + \epsilon} > 0, \qquad u = \bar{p}_a + \bar{p}_b \tag{S7}$$

Whether this raises the score depends on $\beta_1 + \beta_2 h$, so the transformation alone does not imply a universal preference for common cell types. Rank features themselves depend on the branch scores; the derivative above is a conditional derivative, not a gradient through the full discrete ranking process.

For a matched positive LR $m_+$ and negative LR $m_-$ sharing type pair $(a, b)$, the abundance main effect cancels:

$$g_+ - g_- = (z_+ - z_-) + \beta_2 m_{ab}(h_+ - h_-) \tag{S8}$$

The $\beta_1 m_{ab}$ term can change ranking between different type pairs, but cannot by itself explain improved discrimination between two LRs for the same type pair. The interaction term need not cancel. The WU7 main-effect and rank-interaction ablations in Fig. 3A–B therefore diagnose different mechanisms. Likewise, an LR-wide offset cancels within a single LR but can alter cross-LR matched comparisons.

#### S7. Hierarchical quantile transport and the earlier projection

Write $B$ for the frozen raw chain, $H$ for its abundance-gated scores, and $E$ for the gated equal-rank branch. Hier-Q changes the ordering of the score values: for each LR, it assigns the sorted multiset of $H$ values in the order specified by $E$. If $E$ contains exact ties, all members of that tie block receive the mean of the assigned $H$ values. The result is $Q$. Thus the target order comes from $E$, while the values being rearranged come from $H$.

Without ties, this operation preserves the multiset of $H$ values within the LR. Pooling a tie preserves the sum of its assigned values, but does not generally preserve the original multiset or variance. Neither property implies that the resulting scores are probabilities. The purpose is to distinguish a ranking source from a score-scale source. Minimal floating-point adjustments are used when needed to keep distinct target ranks separate.

The earlier small projection combines $H$ with the ungated SpaCCI rank evidence $S_{\text{spa}}$:

$$F = Q + 0.12\, P_Q \left\{ \frac{Z(H) + Z(S_{\text{spa}})}{2} \right\} \tag{S9}$$

The operator $P_Q$ is the tie-aware isotonic projection defined in Section S9. Here $Z$ is global, within-slice standardization: all candidates in that score array contribute to its mean and standard deviation. The archived helper computes $(x - \bar{x})/\max(\text{sd}(x), 10^{-8})$. It uses no labels and does not fit external outcome-dependent parameters.

This earlier projection is a named intermediate configuration in Table S2, not the final IsoFuse-Cal update. Its 0.12 step and ungated auxiliary SpaCCI evidence differ from the final 0.55 step and gated auxiliary branches. Keeping the intermediate names explicit prevents attributing all changes in the ablation sequence to one undifferentiated “calibration” step.

#### S8. Prior-Iso construction and protection of the existing retrieval boundary

The Prior-Iso anchor is constructed from $F$, rather than taken directly from $B$. Define $U = [Z(E)+Z(B)]/2$ and $V = P_F\{Z(U)\}$. Let $\tau$ be the global top-5% cutoff in $F$. Within each LR $m$, interpolate projected values $V$ against the distinct sorted $F$ values at $\tau$, using an endpoint value outside the interpolation range. Denote this constant by $c_m$. The anchor is

$$s_{0,mj} = F_{mj} + 0.60(V_{mj} - c_m) \tag{S10}$$

This is the boundary-protecting construction encoded by the archived `safe_residual` and `protected` routines. It is a fixed score recipe, not an external-donor parameter fit. Its teacher combines the gated equal branch and raw branch, whereas its protected ordering is that of $F$.

The boundary property follows from monotonicity. If $F_{mj} < \tau$, then $V_{mj} \leq c_m$, so $s_{0,mj} \leq F_{mj} < \tau$. If $F_{mj} > \tau$, then $V_{mj} \geq c_m$, so $s_{0,mj} \geq F_{mj} > \tau$. If $F_{mj} = \tau$, interpolation gives $V_{mj} = c_m$ and the score remains exactly at the cutoff. Endpoint extrapolation gives the same inequalities when an LR lies entirely above or below $\tau$. Thus the classifications strictly above, equal to and below the original global boundary are unchanged in exact arithmetic.

This does not mean that every later step preserves global top-5% membership. IsoFuse-Cal subsequently adds a projected auxiliary score without subtracting these boundary constants, so cross-LR retrieval membership may change. The archived protected-stage code asserts both the greater-than and equality masks at the earlier cutoff. The final-stage validation instead asserts within-LR rank equality and Within-LR AP equality. The two checks enforce different constraints and should not be conflated.

#### S9. Tie-block reduction of the isotonic objective

Fix one LR. Sort candidates stably by the anchor $s_0$ and partition exact equalities into consecutive blocks $B_1, \ldots, B_K$. Exact equality, rather than a tunable closeness threshold, defines the protected ties in the archived implementation. Set $w_k = |B_k|$ and $\bar{t}_k = w_k^{-1} \sum_{j \in B_k} t_j$. Constraining each original tie block to share one update value gives

$$\min_{y_1 \leq \cdots \leq y_K} \sum_{k=1}^{K} \sum_{j \in B_k} (y_k - t_j)^2 \tag{S11}$$

The within-block decomposition is

$$\sum_{j \in B_k} (y_k - t_j)^2 = w_k (y_k - \bar{t}_k)^2 + \sum_{j \in B_k} (t_j - \bar{t}_k)^2 \tag{S12}$$

The second term is independent of the fitted value. Minimizing over candidates is therefore exactly equivalent to weighted isotonic regression on the block means with block sizes as weights. Giving each block equal weight would define a different objective whenever tie sizes differ.

The order cone $\{y : y_1 \leq \cdots \leq y_K\}$ is closed and convex. All block weights are positive, making the quadratic objective strictly convex, so the minimizer is unique. The candidate-level fitted vector is obtained by repeating the block value $w_k$ times and undoing the original sorting permutation. This construction preserves original ties even if the auxiliary scores of tied candidates differ.

The archived `make_shape` routine records the stable sorting indices and the start of each exact tie block. The `project` routine reduces the auxiliary values using those boundaries, calls weighted isotonic regression, repeats fitted block values and inverts the permutation. These cached boundaries depend only on the anchor, not on labels or on the auxiliary signal being tested. They can therefore be reused across the 24 candidate configurations without changing the protected relation.

#### S10. Weighted PAVA: pooled blocks and an analytical example

Weighted PAVA starts with one provisional fitted value per original tie block. When the last two fitted blocks violate monotonicity, it replaces them by one block with summed weight and weighted-average response. The process repeats until all adjacent fitted values are nondecreasing. A merged block $C$ has fitted value

$$\widehat{y}_C = \frac{\sum_{k \in C} w_k \bar{t}_k}{\sum_{k \in C} w_k} \tag{S13}$$

Each original block enters and leaves the stack at most once, so this pooling stage is linear in $K$. Its weights come from candidate counts, not labels. Original tie pooling and subsequent violation pooling have different roles: the first imposes protected equalities; the second solves the monotonic least-squares problem.

Consider five illustrative candidates with anchor $s_0 = (0, 1, 1, 3, 4)$ and auxiliary values $t = (0, 1, 4, 2, 5)$. The original tie blocks have weights $(1, 2, 1, 1)$ and means $(0, 2.5, 2, 5)$. The middle two means violate monotonicity and merge to $(2 \times 2.5 + 1 \times 2)/3 = 7/3$. The projected candidate vector is therefore

$$P_{s_0}(t) = (0, 7/3, 7/3, 7/3, 5) \tag{S14}$$

With step 0.55, the updated score is $(0, 2.28333\ldots, 2.28333\ldots, 4.28333\ldots, 6.75)$. The original tie remains exact. Candidates three and four share an update but retain distinct final scores because their anchors differ.

Directly adding $0.55t$ instead gives $(0, 1.55, 3.20, 4.10, 6.75)$, which breaks the original tie. Moreover, applying ordinary isotonic regression to the five individually sorted auxiliary values, without first protecting the anchor tie, gives $(0, 1, 3, 3, 5)$ and still assigns different updates to the originally tied second and third candidates. This example demonstrates why simply sorting the auxiliary vector and calling an isotonic routine is not sufficient to guarantee tie preservation.

#### S11. Strict order preservation, floating-point repair and complexity

Let $p = P_{s_0}(t)$ and $s = s_0 + \lambda p$ with $\lambda \geq 0$. For candidates $u, v$ in the same LR, if $s_0(u) < s_0(v)$, monotonicity gives $p(u) \leq p(v)$, and

$$s(v) - s(u) = s_0(v) - s_0(u) + \lambda\{p(v) - p(u)\} > 0 \tag{S15}$$

If $s_0(u) = s_0(v)$, both are in the same protected tie block, giving $p(u) = p(v)$ and $s(u) = s(v)$. Strict inequalities and exact ties are both retained. A negative step is outside this guarantee. No claim of biological correctness follows from the algebra: errors in the anchor order remain protected as well.

In floating-point arithmetic, adding a large shared increment can collapse distinct representable scores. The archived `preserve_order` routine operates on the distinct anchor blocks. If adjacent fitted block scores satisfy $a_j \leq a_{j-1}$, it first asserts that their discrepancy is below $10^{-10}$, then replaces $a_j$ with $\texttt{nextafter}(a_{j-1}, +\infty)$. It repeats each repaired value across its entire original tie block and restores the candidate order. The discrepancy assertion prevents a substantive nonmonotone update from being hidden as a numerical repair.

The proof concerns the exact operator; the repair is a finite-precision implementation safeguard. Tiny repairs can perturb exact mean identities at machine precision, so the algebraic mean-preservation property below should not be interpreted as a bitwise equality after every numerical safeguard. External validation separately asserts rank equality and Within-LR AP agreement to $10^{-12}$ for the isotonic family.

For one LR, stable sorting costs $O(T^2 \log(T^2))$ and block reduction, pooling and inverse assignment cost $O(T^2)$. The score-calibration stage costs $O(MT^2 \log(T^2))$ overall, with $O(MT^2)$ score storage. This excludes the substantially different upstream deconvolution and tool-specific communication calculations. It is an asymptotic derivation, not a newly measured runtime or hardware benchmark.

#### S12. Mean preservation and decomposition of the projected update

For one LR with $n = 225$ candidates, the feasible isotonic set is invariant under adding a common constant. At the least-squares optimum $p = P_{s_0}(t)$, differentiation along that constant direction gives

$$0 = \left. \frac{d}{dh} \sum_{j=1}^{n} (p_j + h - t_j)^2 \right|_{h=0} = 2 \sum_{j=1}^{n} (p_j - t_j) \tag{S16}$$

Hence $\bar{p} = \bar{t}$. Candidate-count weights preserve this identity after tie-block reduction. Equal weighting of unequal tie blocks would preserve a block mean instead and would not imply the same candidate-level mean.

The final score can therefore be decomposed as

$$s_j = s_{0,j} + \lambda\bar{t} + \lambda(p_j - \bar{t}) \tag{S17}$$

The first term added to the anchor is an LR-wide constant shift. The second changes within-LR score gaps without reversing order. A constant shift alone also satisfies the strict order and tie constraint, and subtracting a row constant from the projected update preserves its monotonicity. Thus mean-only, centered-only and full updates all satisfy that particular constraint for a nonnegative step.

This mathematical decomposition identifies a limitation of the existing experiment. Equality of Within-LR AP validates the constraint but cannot identify whether the observed global retrieval gain arose from the LR mean shift, the centered update, or both. The three components have not been empirically isolated in the reported results. This supplement does not convert that missing comparison into a completed ablation.

As a simple illustration, suppose two different LRs have leading scores 0.80 and 0.90. Adding LR constants 0.20 and 0.00 reverses those two global priorities while leaving every comparison inside either LR unchanged. The numerical example concerns only ordering; it does not attach labels or establish that the change is beneficial. In real evaluation, improvement must be assessed using the complete candidate universe and the separately defined endpoints.

#### S13. Auxiliary branches and the 24-configuration calibration grid

The final auxiliary score is built from the SpaCCI-Gated and Equal-Gated branches. Each is standardized over all candidates in the current slice, then combined as

$$t_\alpha = \alpha Z(S_{\text{SpaCCI-Gated}}) + (1 - \alpha) Z(S_{\text{Equal-Gated}}) \tag{S18}$$

The grid crosses four values $\alpha \in \{0, 0.50, 0.75, 1\}$ with two update sizes $\lambda \in \{0.20, 0.55\}$ and three update constructions. With $p = P_{s_0}(t_\alpha)$, these are

$$u_{\text{projection}} = p \tag{S19}$$

$$u_{\text{head}} = 0.55p + 0.45Z_{\text{LR}}\{q_{0.90}(t_\alpha[m, \cdot])\} \tag{S20}$$

$$u_{\text{pair}} = P_{s_0}\{t_\alpha - \text{mean}_m(t_\alpha)\} \tag{S21}$$

In the head construction, the LR-level 90th percentile is standardized across LRs and broadcast to all type pairs in that LR. In the pair construction, each type-pair column has its across-LR mean removed before projection. The constants 0.55 and 0.45 inside the head construction are not the grid update step $\lambda$, even when the numerical value 0.55 also occurs there.

Each candidate score is $s_0 + \lambda u$, followed by the finite-precision safeguard. All three constructions preserve the specified within-LR relation: a row constant does not change within-row monotonicity, and the pair-centered signal is projected before addition. Table S10 enumerates the complete Cartesian product, rather than describing only the eventual winning configuration.

The 12 configurations with $0 < \alpha < 1$ form the joint-branch selection family. The six configurations at $\alpha = 1$ and the six at $\alpha = 0$ are selected separately for the SpaCCI-only and equal-only branches. Thus 24 configurations are evaluated, but the joint candidate is not chosen by taking an unrestricted maximum over all 24. For IsoFuse-Comp, the final selected joint construction is direct projection with $\alpha = 0.75$ and $\lambda = 0.55$.

#### S14. Geometry-held-out selection and its exact decision rule

Calibration selection uses the Development Cohort only. For each of the three geometry groups, the SpaCCI gate is refit using the other geometries, and the held-out geometry is scored. Native and half-depth views retain their geometry and parent identity. The archived code also fits an all-development coefficient set, identified by `None`, for applying the selected construction outside those geometry folds. The base communication fits are not all refit inside every geometry split; this is not complete nested cross-validation of the entire pipeline.

For configuration $c$, let $\Delta_{gv}^{A}$, $\Delta_{gv}^{R}$ and $\Delta_{gv}^{W}$ be differences from Prior-Iso in Overall AP, top-5% recall and hard-negative win rate for geometry $g$ and depth $v$, after the archived averaging over cases and seeds. Define the two decision flags

$$I_{\text{strict}} = \nVdash\{\min \Delta^A, \min \Delta^R, \min \Delta^W \geq 0;\ \overline{\Delta}^R > 0, \overline{\Delta}^W > 0\} \tag{S22}$$

$$I_{\text{mean}} = \nVdash\{\min \Delta^A \geq -0.002;\ \overline{\Delta}^A \geq 0, \overline{\Delta}^R > 0, \overline{\Delta}^W > 0\} \tag{S23}$$

The archived selector maximizes, lexicographically,

$$\left(I_{\text{strict}}, I_{\text{mean}}, \min(\overline{\Delta}^R, 2\overline{\Delta}^W), \min \Delta^A, \overline{\Delta}^A\right) \tag{S24}$$

The flags rank candidates; they are not an assertion that every separately selected control passes either rule. In particular, single-branch controls are chosen within their own endpoint family, even when that family’s best member fails the mean criterion.

For the selected IsoFuse-Comp joint configuration, the lock records $I_{\text{strict}} = 0$ and $I_{\text{mean}} = 1$. Its worst Overall AP change is $-0.0014997521$, its mean AP change is $0.0001238799$, mean recall change is $0.0039880253$, and mean hard-negative win-rate change is $0.0004487764$. These are changes in fractions, not percentage points. The strict rule fails because a group-level hard-negative difference is negative. The Evaluation Cohort is not used to maximize AP in this selection, and its previously observed results remain exploratory rather than preregistered confirmation.

#### S15. Average precision and eligible macro groups

Average precision is computed as the noninterpolated precision sum weighted by recall increments at distinct descending score thresholds:

$$\text{AP} = \sum_{q} (R_q - R_{q-1}) P_q \tag{S25}$$

All candidates tied at one score threshold are admitted together in that threshold-based calculation. This is not the trapezoidal area under a linearly interpolated precision–recall curve, and AP is not AUROC. A high value under one of these quantities does not determine the other. Positive prevalence differs substantially between the in-protocol and external constructions, so raw AP values across protocols are not directly comparable measures of biological difficulty.

Overall AP flattens the entire candidate array. Let $\mathcal{L}_+$ be LRs with at least one positive and $\mathcal{C}_+$ be type-pair columns with at least one positive. The macro scores are

$$\text{AP}_{\text{within}} = \frac{\sum_{m \in \mathcal{L}_+} \text{AP}_m}{|\mathcal{L}_+|}, \qquad \text{AP}_{\text{cross}} = \frac{\sum_{c \in \mathcal{C}_+} \text{AP}_c}{|\mathcal{C}_+|} \tag{S26}$$

Groups without positives are outside these positive-group macro denominators, but their candidates remain in Overall AP and global top-fraction retrieval. An all-positive group has AP one while containing no positive–

negative comparison; this separates an AP-eligible group from a pairwise-loss-eligible group. The main tables do not turn excluded macro groups into negative observations.

Under the same labels and candidate universe, preserving every strict within-LR comparison and exact tie preserves the threshold sequence used for each row’s AP, hence preserves its macro average. This is an algorithmic consequence, not an additional test that auxiliary evidence is biologically informative. In contrast, Cross-LR AP can change because projection is defined row-wise, not column-wise.

The manuscript’s metric called Cross-LR AP is the macro AP for fixed sender–receiver pairs across LRs. It is not a pooled AP over all LRs and type pairs, and it should not be substituted for Overall AP. This explicit distinction is necessary when discussing a method that improves global retrieval while protecting a pre-existing row-wise ordering.

#### S16. Top-fraction retrieval, ties at the cutoff and arithmetic checks

For a universe of $N$ candidates, the top-5% budget is $K = \lceil 0.05N \rceil$. If the cutoff intersects a tie group, let $h$ be the positive count strictly above that group, $r$ the remaining positions, $u$ the tie size and $v$ its positive count. Expected retrieval under a uniform draw from the boundary group is

$$H_K = h + r\frac{v}{u}, \qquad \text{Precision}_{5\%} = H_K/K, \qquad \text{Recall}_{5\%} = H_K/n_+ \tag{S27}$$

These expressions remove dependence on arbitrary file order within an exact tie. They do not require random repeated tie breaking at evaluation. Expected hits may be fractional in general. The external Prior-Iso and IsoFuse hit counts in Table S5 happen to be integral and identical across the three training seeds.

For U10, U12 and U18, the candidate counts are 31,950, 29,700 and 26,775, giving $K = 1598$, $1485$ and $1339$. Each donor has 36 positives. Prior-Iso hits are $(4, 4, 5)$ and IsoFuse hits are $(5, 4, 6)$, so the mean donor recalls are $13/108 = 12.0370\%$ and $15/108 = 13.8889\%$. Equal positive counts make the pooled-hit recall equal to the equal-donor mean recall in this particular experiment; that equality would not hold automatically with unequal positive counts.

Precision uses a different denominator for each donor. Accordingly,

$$\overline{P}_{\text{Prior}} = \frac{1}{3}\left(\frac{4}{1598} + \frac{4}{1485} + \frac{5}{1339}\right) \tag{S28}$$

$$\overline{P}_{\text{IsoFuse}} = \frac{1}{3}\left(\frac{5}{1598} + \frac{4}{1485} + \frac{6}{1339}\right) \tag{S29}$$

These round to 0.30% and 0.34%, respectively. Dividing the pooled hits by a pooled candidate budget is a different aggregation and is not the stated equal-donor precision summary. Likewise, changing the candidate LR coverage changes both prevalence and the top-5% budget, even if the number of positives remains 36.

#### S17. Matched negatives and independence of comparison records

A matched comparison fixes the directed sender–receiver type pair and compares a positive LR with a negative LR. The in-protocol matching profile contains two coordinates per LR: the spot-mean $\log(1 + \text{CP10000})$ ligand and receptor expression. For each positive, the archived matching routine chooses up to the three nearest negative LRs by Euclidean distance, using a stable sort. Only when at least three eligible negatives exist does this produce three records per positive.

The external construction matches by pre-perturbation expression within the same type pair. Its archived manifests and comparison tables contain exactly 108 records per slice, corresponding to 36 positives with three matches each. The candidates used in these records are not all unique. U10, U12 and U18 contain

104, 102 and 104 distinct negative candidates, respectively. Reusing a negative in several records introduces dependence; counting records is not counting independent biological observations.

For each record, define the score margin $d_j = s_j^+ - s_j^-$ and credit

$$w_j = \nVdash(d_j > 0) + \tfrac{1}{2}\nVdash(d_j = 0), \qquad W = \frac{1}{J}\sum_{j=1}^{J} w_j \tag{S30}$$

Win rate is distinct from AP on the unique set of matched candidates. The archived matched-subset evaluator forms a Boolean candidate mask, so duplicate negative candidates contribute once to that subset AP, but each defined positive–negative record contributes to the win-rate mean. These two denominators need not be equal.

Abundance matching removes one obvious explanation for cross-LR discrimination, but it does not equalize every expression or spatial property. The external positives are generated through expression perturbation, and both tools and labels can respond to those changes. Thus matching is a diagnostic control, not proof that the evaluator has isolated causal signaling or removed all simulator-related shortcuts.

#### S18. External donor inputs, harmonized types and simulation seeds

The external analytical inputs contain 3,500 annotated nuclei for each of U10, U12 and U18. Table S9 reports the harmonized counts actually recorded in those capped inputs. The mapping merges CAF and myCAF into CAF; CD4 T, CD8 T and Treg into T; B into B cell; Dendritic into DC; Vascular into Endothelial; and Natural killer into NK. It retains the common 15-column output vocabulary even when an analytical input has zero nuclei assigned to a category.

The number of categories with at least 20 nuclei after capping is seven for U10, six for U12 and eight for U18. These are analytical-input summaries, not full-source eligibility counts. Source-level screening criteria must not be silently reinterpreted as a condition that every capped input still satisfies. In particular, the U12 count table does not support saying that its capped input contains seven types with at least 20 nuclei. Zero counts here also do not establish true absence of those populations from the donor’s tissue.

The simulation seed is separate from the three model-fitting seeds. The external slice seeds are 2026120710, 2026120712 and 2026120718 for U10, U12 and U18. A single generated slice is scored with model seeds 20261204, 20261205 and 20261206. Changing the model seed does not generate a new donor, a new positive set or a new matched-negative table. Table S8 provides the corresponding diagnostic slice seeds.

The external manifests document 256 spots, 12 sampled cells per spot, perturbations using disjoint ligand and receptor genes, and nearest baseline-expression negative matching within type pairs. They do not turn the simulated grid into an experimentally measured spatial section. Candidate LR counts differ between donors because the evaluated candidate sets differ; the score-array dimensions and top-fraction denominators are therefore verified separately for each donor.

#### S19. Per-seed arithmetic and donor aggregation

Let $W_{dr}$ be win rate for donor $d$ and model seed $r$. The reported donor quantity is $\bar{W}_d = \frac{1}{3}\sum_{r=1}^{3} W_{dr}$, followed by equal averaging over donors. With 108 records and half credit for ties, a single run lies on a grid with step $1/216$. A three-seed mean lies on a finer grid; it need not be obtainable as the score from one set of 108 comparisons.

Table S5 contains no ties for the external Prior-Iso and IsoFuse runs. The three previously ambiguous percentages follow directly from their win counts:

$$\bar{W}_{\text{U10,Prior}} = (62 + 62 + 61)/324 = 57.10\% \tag{S31}$$

$$\bar{W}_{\text{U12,IsoFuse}} = (60 + 59 + 60)/324 = 55.25\% \tag{S32}$$

$$\bar{W}_{\text{U18,Prior}} = (64 + 65 + 64)/324 = 59.57\% \tag{S33}$$

The 324 denominator here represents three repeated model evaluations of 108 shared records. It is not three independent sets of biological pairs. Across both methods, three seeds and three donors, the archived reconciliation covers 18 runs and 1,944 record evaluations. These counts describe numerical reconstruction coverage, not an effective sample size for donor-level inference.

Seed-invariant top-5% hits are summarized once per donor, while win rates retain the mean over seeds. The coexistence of one Hits/36 entry and a three-seed mean percentage in Table S3 therefore has a defined explanation. A sample-level seed spread is not a confidence interval for a population of donors. With only three external donors, the manuscript reports their individual results and descriptive means rather than treating hundreds of correlated candidate records as independent donor replicates.

The comparison is also heterogeneous: IsoFuse gains one hit in U10 and one in U18, but none in U12; U12’s matched-negative win rate decreases. The mean retrieval improvement does not justify replacing these donor-specific outcomes with a claim of universal improvement.

#### S20. Diagnostic outcome transitions and fractional credit

The LR-offset diagnosis uses 324 fixed matched records from U5, U7 and U8. Each record is assigned a before/after state in $\{\text{win}, \text{tie}, \text{loss}\}$. Table S6 is the complete $3 \times 3$ transition table, including unchanged outcomes. Its rows sum to 142 wins, 119 ties and 63 losses before the offset; columns sum to 161 wins, zero ties and 163 losses afterwards.

Before credit is $142 + 119/2 = 201.5$, giving $201.5/324 = 62.1914\%$. After credit is $161/324 = 49.6914\%$. The decrease is

$$\Delta W = \frac{161 - 201.5}{324} = -0.125 \tag{S34}$$

Thus the reported change is minus 12.50 percentage points. The 100 worsened records comprise five win-to-loss and 95 tie-to-loss transitions. The 24 improvements are tie-to-win. Their credit change is $-5 - 95/2 + 24/2 = -40.5$, consistent with the total. Treating all 100 and 24 as complete win/loss flips would instead use the wrong accounting.

An LR-shared offset cannot change type-pair order inside that LR, since the same value is added to all 225 entries. However, matched comparisons hold a type pair fixed and compare different LRs, whose offsets need not be equal. This explains how an offset can leave within-LR discrimination unchanged while changing matched-negative discrimination or Overall AP.

The diagnosis is descriptive evidence about the archived adjustment on this cohort. It does not establish that every LR offset will fail, nor that removing the offset is the sole way to improve retrieval. Similarly, the WU7 ablation concerns one donor represented by three simulated slices, not three independent patients. These distinctions keep the mechanism interpretation aligned with the actual perturbation and replication units.

#### S21. Composite score, paired bootstrap and statistical interpretation

The composite statistic is an auxiliary summary of Overall AP, top-5% recall $R$ and hard-negative win rate $W$, relative to IsoFuse (subscript 0):

$$S = \frac{1}{3}\left[\log\frac{\text{AP}}{\text{AP}_0} + \log\frac{R}{R_0} - \log\frac{1-W}{1-W_0}\right] \tag{S35}$$

The first two terms favor higher AP and recall. The third compares matched-negative failure rates, favoring a smaller $1 - W$. IsoFuse has $S = 0$ by definition, and a negative value favors the reference under this particular aggregation. It is not a calibrated probability, likelihood ratio for biological truth or replacement for the three component endpoints.

The ratio requires positive AP and recall and nonzero failure rates. The reported comparisons are in that interior domain. Extending the statistic to exact zero or one would require a separately specified convention; this supplement does not insert an unreported pseudocount. The factor $1/3$ balances three log terms, but it does not prove that these correlated endpoints have equal scientific importance.

For the in-protocol interval, metrics are first averaged over depth and model seed within each parent. For bootstrap draw $b$, sample 30 parents with replacement, use the same indices for every method and the reference, recompute the metric means, and then compute $S^{(b)}$ from those means. The interval is the 2.5th and 97.5th percentiles of 2,000 draws with seed 42. This is not the mean of parent-specific log ratios and is not a candidate-level bootstrap.

Paired resampling preserves method correlation within a parent. It does not make shared spatial templates independent, remove exploratory model-selection effects or reconstruct a fully nested design. The parent-paired Holm-adjusted comparisons reported in the main text concern their stated hypotheses; they should not be relabeled as significant because a different composite or unadjusted endpoint looks favorable. The three external donors are summarized separately rather than receiving the same 30-parent bootstrap.

#### S22. Prediction/evaluation separation and a reproducible replay contract

The archived validation checks the model lock, coefficient hash, preceding recipe lock and base-fit hash before replay. Prediction loads frozen score fields, constructs the auxiliary branches and writes a donor/upstream-specific compressed array containing LR identifiers, type identifiers, anchor scores and selected model outputs. A receipt stores the new prediction path and SHA-256. Evaluation subsequently verifies those prediction hashes and opens the corresponding label and matched-pair files.

The validation routine asserts identical LR and type arrays in the archived predictions and truth, equal score/label shape and finite scores. For every model seed it compares the Within-LR AP of Prior-Iso with the selected joint and single-branch projected outputs, using tolerance $10^{-12}$. The candidate-key alignment occurs before numerical metric calculation, not by sorting scores against labels independently.

The interface can be summarized as the following replay sequence; this is specification pseudocode, not evidence of an additional executed experiment:

1. Verify code, checkpoint, coefficient and input identities against the run records.

2. Build the complete LR/sender/receiver index and align each tool’s evidence by keys.

3. Apply frozen base scorers and their source-context scalers; construct $H, E, Q, F, s_0$.

4. Standardize the two auxiliary branches, mix them using the selected $\alpha$, and project within anchor tie blocks.

5. Add the selected nonnegative update and perform the documented finite-precision check.

6. Save complete scores, identifiers and hashes before label-based evaluation.

7. Independently align labels, compute every stated endpoint and aggregate first within parent or donor, then across biological units.

The existing numerical audit reconstructed 18 external runs and the 324 diagnostic transitions without refitting models. Its hash checks establish file identity and numerical traceability for those records. Their role is computational integrity, rather than evidence of statistical independence or biological efficacy. Tables S11–S12 identify which objects are predictive inputs, fixed model state and evaluation-only data, preventing labels or matched-pair outcomes from becoming input features during a purported replay.

#### S23. Composition quality metrics and alignment of predicted proportions

The archived external quality evaluator aligns the reference composition table to the prediction’s spot index and type columns before subtracting arrays. A numerical difference calculated on independently sorted tables would be meaningless even if both arrays had the same dimensions. With aligned prediction $p_{ic}$ and reference proportion $p^*_{ic}$, the reported pooled errors are

$$\text{MAE} = \frac{1}{N_s T} \sum_{i,c} |p_{ic} - p^*_{ic}|, \qquad \text{RMSE} = \left\{ \frac{1}{N_s T} \sum_{i,c} (p_{ic} - p^*_{ic})^2 \right\}^{1/2} \tag{S36}$$

These quantities give each spot/type entry equal weight. They are not weighted by the abundance of the type or the number of nuclei sampled to a spot. RMSE puts more weight on large errors than MAE; neither determines the quality of the specific sender and receiver estimates that a communication candidate uses.

For each spot, let $q_i = (p_i + p^*_i)/2$. The base-2 Jensen–Shannon divergence is

$$\text{JSD}_i = \frac{1}{2} \sum_c p_{ic} \log_2 \frac{p_{ic}}{q_{ic}} + \frac{1}{2} \sum_c p^*_{ic} \log_2 \frac{p^*_{ic}}{q_{ic}}, \qquad \text{JSD} = \frac{1}{N_s} \sum_i \text{JSD}_i \tag{S37}$$

Terms of the form $0 \log(0/q)$ contribute zero. The archived code squares the output of the Jensen–Shannon distance routine before taking its spot mean; reporting that unsquared distance instead would change the endpoint. This definition also fixes the logarithm base, so values from natural-log divergence should not be substituted without conversion.

Spatial Pearson correlation is computed separately for each type across spots. If $\mathcal{T}_v$ contains types for which both predicted and reference spot profiles have nonzero standard deviation, the macro statistic is

$$\overline{r} = \frac{1}{|\mathcal{T}_v|} \sum_{c \in \mathcal{T}_v} \frac{\sum_i (p_{ic} - \bar{p}_c)(p^*_{ic} - \bar{p}^*_c)}{\sqrt{\sum_i (p_{ic} - \bar{p}_c)^2 \sum_i (p^*_{ic} - \bar{p}^*_c)^2}} \tag{S38}$$

Constant types are outside this correlation denominator, not assigned an artificial correlation of zero. A high spatial correlation does not ensure correct absolute proportions, and low average RMSE does not ensure preservation of all rare-type neighborhoods. Consequently, composition quality and communication performance are reported as distinct endpoints. The final score-calibration stage does not change $P$, so its score updates cannot be described as improvements in composition accuracy.

#### S24. Upstream-specific locked recipes and interpretation of transfer

The archived model lock contains separate selected constructions for TypeExpert, HVGStable, AdRoit and MuSiC inputs. Their joint choices are direct projection with mixture/step $(0.75, 0.55)$, $(0.50, 0.55)$, $(0.75, 0.20)$ and $(0.50, 0.55)$, respectively. Table S13 records the corresponding endpoint controls. All of these choices use the same candidate-grid definition, projection operator and selection algorithm, but they are not numerically identical fitted models.

The external replay retrieves gate coefficients and earlier score recipes by upstream method and training seed. It uses the all-development coefficient identifier for external donors rather than refitting a geometry-fold gate on those donors. Thus “the same IsoFuse procedure” means the same sequence of operations and development-only selection protocol. It must not be read as a claim that every upstream input is passed through an identical coefficient vector or an identical mixture/step pair.

This distinction affects interpretation of Table 3B. That table evaluates each upstream within the frozen procedure and its associated settings. It does not isolate the causal effect of changing only the composition matrix while holding every downstream parameter fixed. Conversely, holding one downstream scorer fixed while swapping upstream inputs answers a different transfer question. Neither experiment alone proves that the estimator with the lowest composition error must maximize communication AP.

The observed nonmonotonic relation can arise because composition errors are type- and location-specific, tool evidence responds differently to those errors, and score fusion changes the relative importance of tools and candidate groups. These are possible explanations, not mechanisms established by a completed intervention experiment here. A controlled parameter-fixed swap and channel-specific intervention would be needed to attribute the effect to a particular path. The present supplement documents the archived settings so that this distinction is explicit rather than hidden in implementation names.

#### S25. Optimality conditions and an independent projection check

The weighted-mean formula for pooled blocks is useful, but it is not by itself a complete optimality condition. To characterize the solution, write the reduced objective with a factor one half and impose $y_k - y_{k+1} \leq 0$:

$$\mathcal{L}(y, \mu) = \frac{1}{2} \sum_{k=1}^{K} w_k (y_k - \bar{t}_k)^2 + \sum_{k=1}^{K-1} \mu_k (y_k - y_{k+1}) \tag{S39}$$

Set $\mu_0 = \mu_K = 0$. The Karush–Kuhn–Tucker conditions are primal feasibility, nonnegative multipliers, stationarity and complementary slackness:

$$y_k \leq y_{k+1}, \qquad \mu_k \geq 0 \tag{S40}$$

$$w_k (y_k - \bar{t}_k) + \mu_k - \mu_{k-1} = 0 \tag{S41}$$

$$\mu_k (y_k - y_{k+1}) = 0 \tag{S42}$$

The objective is convex and the constraints are linear, so these conditions characterize its unique minimizer. Summing stationarity through block $j$ gives a convenient check:

$$\sum_{k=1}^{j} w_k (y_k - \bar{t}_k) = -\mu_j \leq 0 \tag{S43}$$

The cumulative weighted residual is zero at the last block. At a strict increase between fitted blocks, complementary slackness forces the corresponding multiplier and cumulative residual to zero. These conditions can check a projected vector without relying on a second call to the same PAVA routine.

For the analytical example in S10, $w = (1, 2, 1, 1)$, $\bar{t} = (0, 2.5, 2, 5)$ and $\widehat{y} = (0, 7/3, 7/3, 5)$. The cumulative weighted residuals are $(0, -1/3, 0, 0)$, giving nonnegative multipliers $(0, 1/3, 0)$. The only positive multiplier lies at the pooled equality. The reduced weighted squared error is $1/6$, whereas the candidate-level squared error is $14/3$; their difference $9/2$ is exactly the constant within-tie sum of squares from S9. Thus the block reduction, the fitted values and the mean identity are mutually consistent.

This is an algebraic verification of the illustrative operator, not a new trained model or an additional communication result. The same distinction applies to checking the fixed-coefficient logistic gradient from S6 by finite differences: it validates a mathematical implementation on a defined input, without demonstrating biological efficacy or adding independent samples.

**Table S1:** Upstream cell-type composition accuracy on the In-Protocol Evaluation Cohort (GSE242230-Eval; 60 depth views across 30 parent samples).

| Upstream Method | Combined RMSE ↓ | Combined JSD ↓ | Combined Pearson ↑ | Native-Depth RMSE ↓ | Half-Depth RMSE ↓ |
| --- | ---: | ---: | ---: | ---: | ---: |
| **IsoFuse-Comp** | **0.059616** | **0.080014** | **0.900127** | **0.059674** | **0.059558** |
| HVGStable | 0.063501 | 0.081305 | 0.887695 | 0.063248 | 0.063755 |
| AdRoit | 0.067984 | 0.096513 | 0.889122 | 0.068214 | 0.067754 |
| MuSiC | 0.081751 | 0.141910 | 0.854586 | 0.083243 | 0.080260 |

**Table S2:** Progressive downstream module ablations on the In-Protocol Evaluation Cohort (GSE242230-Eval) using IsoFuse-Comp composition inputs.

| Downstream Method | Overall AP | Within-LR AP | Cross-LR AP | Top-5% Precision | Top-5% Recall |
| --- | ---: | ---: | ---: | ---: | ---: |
| IsoFuse-Comm-Raw | 0.505401 | 0.694157 | 0.639985 | 40.30% | 64.01% |
| IsoFuse-Comm-Gated | 0.589735 | 0.732384 | 0.640276 | 43.17% | 68.82% |
| Equal-Gated | 0.556188 | **0.743204** | 0.637648 | 43.24% | 68.83% |
| Hier-Q | 0.594353 | **0.743204** | 0.638123 | 43.38% | 69.09% |
| Hier-Q + Early Small Projection (0.12) | **0.594848** | **0.743204** | 0.639064 | **43.40%** | 69.10% |
| **IsoFuse (Final Locked)** | 0.593294 | **0.743204** | **0.641017** | **43.57%** | **69.41%** |

**Table S3:** Per-donor external results on GSE202051-Test (U10, U12, U18; IsoFuse-Comp inputs). Metrics are means across three training seeds, each using the same 108 matched comparison records; hits are identical across seeds.

| Donor | Method | Overall AP | Within-LR AP | Top-5% Recall (Hits/36) | Hard-Neg Win |
|---|---|---|---|---|---|
| U10 | Prior-Iso → **IsoFuse** | 0.002952 → **0.002982** | 0.054754 (exact) | 11.11% (4) → **13.89% (5)** | 57.10% → **59.26%** |
| U10 | SpaCCI-Gated | 0.004025 | 0.076634 | 27.78% (10) | 68.52% |
| U12 | Prior-Iso → **IsoFuse** | 0.003527 → **0.003595** | 0.084649 (exact) | 11.11% (4) → 11.11% (4) | 57.41% → 55.25% |
| U12 | SpaCCI-Gated | 0.004644 | 0.086041 | 25.00% (9) | 67.13% |
| U18 | Prior-Iso → **IsoFuse** | 0.003417 → **0.003638** | 0.074802 (exact) | 13.89% (5) → **16.67% (6)** | 59.57% → **62.96%** |
| U18 | SpaCCI-Gated | 0.004816 | 0.106840 | 11.11% (4) | 51.39% |

**Table S4:** Configuration definitions and parameter sources. Parameters are not updated during external evaluation.

| Configuration | Construction and role | Parameter source |
|---|---|---|
| IsoFuse-Comm-Raw | Frozen three-tool learned fusion, native-strength residual and LR offset, denoted $B_{\text{raw}}$. | Archived base models |
| IsoFuse-Comm-Gated / Equal-Gated | Two-parameter gates applied to $B_{\text{raw}}$ and the SpaCCI+COMMOT equal rank, yielding $H$ and $E$. | Gates fitted on Development Cohort |
| Hier-Q | Reassign sorted $H$ scores according to $E$ within each LR and pool exact ties, yielding $Q$. | No added fit parameters |
| Early projection | $F = Q + 0.12P_Q\{[Z(H) + Z(S_{\text{SpaCCI}})]/2\}$. | Archived earlier recipe |
| Prior-Iso | $s_0$ combines $F$ with boundary-protected head recalibration (step 0.60); see Supplementary Methods. | Recipe selected on Development Cohort |
| IsoFuse | Order-preserving update of $s_0$ with gated auxiliary branches, $\alpha = 0.75$, $\lambda = 0.55$; includes Comp, Comm and Cal. | Selected on Development Cohort; fixed externally |

**Table S5:** External donor outcomes by training seed. Each donor–seed–method run contains 108 comparison records and none of the listed comparisons is tied. Win counts are each measured against the matched negative and are therefore not complementary. Seeds share the same donor-level pairs and are not independent biological replicates.

| Donor | Seed | Prior-Iso wins vs. matched negative (108 records) | IsoFuse wins vs. matched negative (108 records) | Prior-Iso win rate | IsoFuse win rate | Hits/36 |
|---|---|---|---|---|---|---|
| U10 | 20261204 | 62 | 64 | 57.41% | 59.26% | 4 → 5 |
| U10 | 20261205 | 62 | 65 | 57.41% | 60.19% | 4 → 5 |
| U10 | 20261206 | 61 | 63 | 56.48% | 58.33% | 4 → 5 |
| U12 | 20261204 | 62 | 60 | 57.41% | 55.56% | 4 → 4 |
| U12 | 20261205 | 62 | 59 | 57.41% | 54.63% | 4 → 4 |
| U12 | 20261206 | 62 | 60 | 57.41% | 55.56% | 4 → 4 |
| U18 | 20261204 | 64 | 68 | 59.26% | 62.96% | 5 → 6 |
| U18 | 20261205 | 65 | 68 | 60.19% | 62.96% | 5 → 6 |
| U18 | 20261206 | 64 | 68 | 59.26% | 62.96% | 5 → 6 |

**Table S6:** Win/tie/loss transitions after adding the LR offset. Rows denote before and columns after, pooling 324 fixed matched records from U5/U7/U8.

| Before/after | Win | Tie | Loss | Total |
|---|---|---|---|---|
| Win | 137 | 0 | 5 | 142 |
| Tie | 24 | 0 | 95 | 119 |
| Loss | 0 | 0 | 63 | 63 |

Before credit is $142 + 0.5 \times 119 = 201.5$; after credit is $161$. The win-rate decline is $(201.5 - 161)/324 = 12.50$ percentage points. The 100 worsened outcomes are not all win-to-loss flips; the 24 improvements are tie-to-win transitions.

### Additional experimental documentation

**Table S7:** Notation, dimensions and roles. Spots, candidates, matched records and biological units are distinct.

| Symbol | Meaning | Dimension or convention |
| --- | --- | --- |
| $N_s$ | Spatial spots in a slice | 256 for the semi-synthetic grids |
| $G$ | Observed genes | Input-specific; identifiers aligned |
| $T$ | Harmonized cell types | 15; ordered sender and receiver axes |
| $M$ | Eligible LR pairs | 65 internally; donor-specific externally |
| $X$ | Expression matrix | $N_s \times G$ |
| $P_e$ | Expert composition | $N_s \times 15$; nonnegative rows summing to one |
| $w_{e,c}$ | Expert/type weight | $3 \times 15$; softmax over experts |
| $B, H, E$ | Raw, gated-full and gated-equal scores | $M \times 225$ |
| $Q, F$ | Hier-Q and early-projection scores | $M \times 225$ |
| $s_0$ | Prior-Iso anchor | $M \times 225$ |
| $t$ | Mixed auxiliary evidence | $M \times 225$ |
| $B_k, w_k$ | Original tie block and its size | $w_k = \lvert B_k \rvert$ |
| $P_{s_0}(t)$ | Tie-aware isotonic projection | $M \times 225$ |
| $s$ | Final score | $s_0 + \lambda P_{s_0}(t)$ |
| $K$ | Global top-fraction budget | $\lceil 0.05(225M) \rceil$ |
| $J$ | Matched comparison records | 108 per semi-synthetic slice |
| $W$ | Matched-negative win rate | Mean of 1 / 0.5 / 0 credits |

**Table S8:** Per-slice simulation inventory. All slices use 256 spots and 12 cells per spot. The 36/108 column distinguishes positive candidates from comparison records. The three WU7 rows are not independent donors.

| Slice | Simulation seed | LRs | Candidates | Top-5% K | Pos./records | Prevalence |
| --- | --- | --- | --- | --- | --- | --- |
| PDAC-A | 2026120611 | 178 | 40,050 | 2003 | 36 / 108 | 0.0899% |
| PDAC-B | 2026120621 | 166 | 37,350 | 1868 | 36 / 108 | 0.0964% |
| wu07 | 2026120601 | 164 | 36,900 | 1845 | 36 / 108 | 0.0976% |
| wu07 | 2026120602 | 184 | 41,400 | 2070 | 36 / 108 | 0.0870% |
| wu07 | 2026120603 | 169 | 38,025 | 1902 | 36 / 108 | 0.0947% |
| U10 | 2026120710 | 142 | 31,950 | 1598 | 36 / 108 | 0.1127% |
| U12 | 2026120712 | 132 | 29,700 | 1485 | 36 / 108 | 0.1212% |
| U18 | 2026120718 | 119 | 26,775 | 1339 | 36 / 108 | 0.1345% |
| U5 | 2026120655 | 134 | 30,150 | 1508 | 36 / 108 | 0.1194% |
| U7 | 2026120657 | 129 | 29,025 | 1452 | 36 / 108 | 0.1240% |
| U8 | 2026120658 | 126 | 28,350 | 1418 | 36 / 108 | 0.1270% |

**Table S9:** Cell-type counts in the capped external analytical inputs. Display order is not a replacement for the serialized runtime type order. Zero counts do not establish tissue absence and do not replace source-level eligibility statistics.

| Type | U10 | U12 | U18 |
| --- | ---: | ---: | ---: |
| Acinar | 7 | 0 | 38 |
| B cell | 2 | 9 | 2 |
| CAF | 1423 | 808 | 418 |
| DC | 101 | 5 | 37 |
| Endothelial | 307 | 149 | 214 |
| Erythrocyte | 0 | 0 | 0 |
| Macrophage | 616 | 194 | 412 |
| Malignant | 785 | 2117 | 2136 |
| Mast | 16 | 41 | 2 |
| Monocyte_FCN1 | 0 | 0 | 0 |
| NK | 100 | 14 | 176 |
| Plasma | 0 | 0 | 7 |
| Platelets | 0 | 0 | 0 |
| Stellate | 0 | 0 | 0 |
| T | 143 | 163 | 58 |
| **Total** | 3500 | 3500 | 3500 |
| Types with at least 20 nuclei | 7 | 6 | 8 |

**Table S10:** Complete 24-configuration calibration grid: 12 joint and six candidates in each endpoint family. These are the archived calibration constructions, not 24 new model trainings or external-label selections.

| No. | Construction | $\alpha$ | $\lambda$ | Selection family | Note |
| ---: | --- | ---: | ---: | --- | --- |
| 1 | projection | 0.00 | 0.20 | Equal-only | |
| 2 | projection | 0.00 | 0.55 | Equal-only | |
| 3 | projection | 0.50 | 0.20 | Joint | |
| 4 | projection | 0.50 | 0.55 | Joint | |
| 5 | projection | 0.75 | 0.20 | Joint | |
| 6 | projection | 0.75 | 0.55 | Joint | Final joint choice |
| 7 | projection | 1.00 | 0.20 | SpaCCI-only | |
| 8 | projection | 1.00 | 0.55 | SpaCCI-only | |
| 9 | head | 0.00 | 0.20 | Equal-only | |
| 10 | head | 0.00 | 0.55 | Equal-only | |
| 11 | head | 0.50 | 0.20 | Joint | |
| 12 | head | 0.50 | 0.55 | Joint | |
| 13 | head | 0.75 | 0.20 | Joint | |
| 14 | head | 0.75 | 0.55 | Joint | |
| 15 | head | 1.00 | 0.20 | SpaCCI-only | |
| 16 | head | 1.00 | 0.55 | SpaCCI-only | |
| 17 | pair | 0.00 | 0.20 | Equal-only | |
| 18 | pair | 0.00 | 0.55 | Equal-only | |

| No. | Construction | $\alpha$ | $\lambda$ | Selection family | Note |
|---:|---|---:|---:|---|---|
| 19 | pair | 0.50 | 0.20 | Joint | |
| 20 | pair | 0.50 | 0.55 | Joint | |
| 21 | pair | 0.75 | 0.20 | Joint | |
| 22 | pair | 0.75 | 0.55 | Joint | |
| 23 | pair | 1.00 | 0.20 | SpaCCI-only | |
| 24 | pair | 1.00 | 0.55 | SpaCCI-only | |

**Table S11:** Prediction/evaluation field contract. The seed suffix denotes one of 20261204, 20261205 and 20261206. Predictions and labels must align by identical LR and type identifiers.

| Field | Meaning | Shape | Use |
|---|---|---|---|
| `lr` | LR identifiers | M | Prediction alignment |
| `types` | Ordered type names | 15 | Both sender and receiver axes |
| `S0` | Frozen raw chain | $M \times 15 \times 15$ | Input to later branches |
| `SpaCCI / stLearn / COMMOT` | Exported tool rank evidence | $M \times 15 \times 15$ | Predictive evidence |
| `equal_SpaCCI_COMMOT` | Equal-tool rank branch | $M \times 15 \times 15$ | Predictive evidence |
| `m` | Mean-abundance transform | $15 \times 15$ | Broadcast along LR axis |
| `PriorProtected__seed` | Prior-Iso | $M \times 15 \times 15$ | Fixed starting score |
| `Joint__seed` | Selected joint update | $M \times 15 \times 15$ | IsoFuse score |
| `SpaOnly__seed / EqualOnly__seed` | Selected endpoint controls | $M \times 15 \times 15$ | Separate control outputs |
| `labels` | Positive indicators | $M \times 15 \times 15$ | Evaluation only |
| `matched_pairs` | Positive/negative keys | 108 records | Evaluation only |
| `sha256` | File identity | 64 hex characters | Integrity check; not a feature |

**Table S12:** Verified parameters, fixed recipes and evaluation settings. Equal numerical values do not identify the same parameter; simulation, model-fitting and bootstrap seeds have different roles.

| Item | Value | Scope |
| --- | --- | --- |
| Cell types | 15 | Input harmonization, not tuned externally |
| Frozen features | 2,000 | Reference list |
| Rank-fusion weights | 0.3317 / 0.0237 / 0.6446 | SpaCCI / stLearn / COMMOT |
| Gate regularization | 0.02 | Pairwise logistic fitting |
| Gate iteration ceiling | 200 | L-BFGS-B |
| SpaCCI fold coefficient bounds | $[-2, 2]^2$ | Verified geometry-fold fitter |
| Earlier projection step | 0.12 | Fixed intermediate recipe |
| Prior boundary step | 0.60 | Fixed anchor recipe |
| Final mixture / step | 0.75 / 0.55 | Development-selected joint update |
| Group AP tolerance | 0.002 | Worst-group AP selection criterion |
| Rank collision bound | $10^{-10}$ | Assertion before nextafter repair |
| External AP identity tolerance | $10^{-12}$ | Within-LR validation check |
| Bootstrap draws / seed | 2,000 / 42 | Parent-paired numerical interval |
| External positives / matches | 36 / 108 | Per simulated slice; labels for evaluation |

**Table S13:** Selected upstream-specific recipes from the existing lock, not a new selection. Entries are mixture/step pairs; all listed constructions use direct projection.

| Upstream | Joint | SpaCCI endpoint | Equal endpoint |
| --- | ---: | ---: | ---: |
| TypeExpert | 0.75 / 0.55 | 1.00 / 0.55 | 0.00 / 0.55 |
| HVGStable | 0.50 / 0.55 | 1.00 / 0.20 | 0.00 / 0.20 |
| AdRoit | 0.75 / 0.20 | 1.00 / 0.20 | 0.00 / 0.55 |
| MuSiC | 0.50 / 0.55 | 1.00 / 0.20 | 0.00 / 0.20 |
